# Massive satellite arrays drive 20 million years of chromosome-end restructuring across the *Pistacia* super-pangenome

**DOI:** 10.64898/2026.12.02.770714

**Authors:** Chaehee Lee, Pablo Carbonell-Bejerano, Matthew W. Davis, Satoyo Oya, Vianney Ahn, Nattana Thongsima, Kuntal Kumar Dey, Franklin Lewis, Adela Mena-Morales, Annalisa Marchese, Antonio Giovino, Esaú Martínez Burgos, Francesco Paolo Marra, Lourdes Marchante Cuevas, Luca Comai, Richard Michelmore, Patrick J. Brown, J. Grey Monroe

## Abstract

Satellite repeats shape genome stability and chromosome evolution, yet their diversity and mutational dynamics remain poorly understood. Here we characterize a novel class of megabase-scale chromosome-terminal satellite arrays in pistachio (*Pistacia* spp.). Composed of tandemly-repeated ∼178-bp monomers, these arrays accumulate unilaterally at chromosome ends, occupy up to 38% of a chromosome and are distinct from CENH3-defined centromeres. We resolved 368 arrays (>8 million monomers) across 38 cultivated pistachio and wild *Pistacia* haplotypes, revealing well-conserved consensus sequences consistent with an origin dating back ∼20 million years. Monomer-resolved architectures reveal mosaics of inverted blocks punctuated by degraded interstitial telomeric sequences, signatures of historical intra- and interchromosomal rearrangement. We identify two major expansion modes: local tandem amplification of multi-monomer blocks and long-range inverted duplications, with repeats exchanged between chromosomes and species. Their persistence may reflect recurrent amplification, adaptive functions, or transmission advantages. These findings reveal how ancient satellite families generate extensive chromosome-end structural diversity over deep evolutionary timescales.

## Introduction

Large blocks of heterochromatin have been recognized cytologically for nearly a century^1^, yet have remained among the least resolved regions of eukaryotic genomes because their long, highly similar repeats resist accurate assembly and sequence-level in depth analysis. Satellite DNA, composed of tandemly repeated sequence monomers, is a major component of these regions and occurs at centromeres, telomeres, and interstitial heterochromatic domains such as maize knobs^1–3^. Recent advances in long-read sequencing and telomere-to-telomere genome assembly now overcome this long-standing barrier, exposing previously inaccessible repetitive regions to direct structural and evolutionary analysis^4–6^.

Centromeres are the best characterized genomic context for large satellite arrays, which undergo extensive amplification, homogenization, transposon invasion, and structural turnover. This is especially true in model systems such as human^6^, *Arabidopsis*^7,8^, rice^9^, maize^4,10^, but has recently begun to be explored at the Tree of life-scale^11^. Complete assemblies and comparative analyses have begun to reveal how these arrays differ among chromosomes, haplotypes and species, establishing centromeres as the primary model for understanding satellite DNA evolution.

Far less is known about megabase-scale satellite arrays outside centromeres. These include: i) highly variable interstitial arrays, called knobs, in maize that can act as neocentromeres leading to meiotic drive^1,10,12–14^, ii) interstitial arrays in hybrid aspen, originated from ancestral LTR retrotransposons^15^, iii) arrays at chromosome ends adjacent to telomeric repeats as observed in species, such as apes^16,17^, potatoes^18,19^, and pistachio^20,21^. Together, these studies establish that megabase-scale satellite arrays outside of centromeres can vary extensively in chromosomal distribution and abundance, develop high-order repeat (HOR) blocks, acquire specialized functions and arise from distinct evolutionary origins. However, the specific sequence structure and evolution of these chromosome-scale phenomena remains poorly understood. In particular, few systems have resolved how array architecture and sequence composition vary between homologous and nonhomologous chromosomes, among individuals and across species, or how megabase-scale arrays expand, contract, and reorganize over evolutionary time. Deciphering these dynamics is essential to understand how highly similar satellite monomers can give rise to exceptionally diverse chromosome-scale architectures.

Here we resolve the architecture and evolutionary dynamics of massive chromosome-terminal satellite arrays using a genus-scale, haplotype-resolved *Pistacia* super-pangenome spanning most recognized species in the genus, comprising 38 haplotypes from eight *P. vera* cultivars and ten wild species. Across 368 arrays containing over 8 million individual ∼178-bp monomers, we reconstruct satellite evolution from individual repeat units to megabase-scale chromosome domains that can occupy up to ∼38% of a chromosome and ∼13% of an assembled genome. With striking coalescence of the underlying monomer sequence to a distinct sequence ancestor, the arrays show extreme variation in size and architecture among haplotypes, chromosomes, cultivars and species, revealing rapid structural turnover coupled with concerted sequence exchange. Their phylogenetic distribution traces their origin to before the diversification of *Pistacia*, while comparative and monomer-resolved analyses reveal ongoing expansion, contraction and chromosome-to-chromosome movement driven by recurrent local tandem amplification and long-range, inversion-associated duplication. Together, these findings extend satellite genomics beyond its predominantly centromeric framework and reveal mechanisms by which massive non-centromeric arrays emerge, diversify and reshape chromosome architecture. These findings establish the groundwork to test hypotheses about their importance in domesticated pistachio for genetic diversity, genome stability, and reproductive biology.

## Results

### High-quality genome assembly enables accurate megabase-scale terminal satellite array assembly

We sequenced eight *Pistacia vera* cultivars and ten additional *Pistacia* species with PacBio HiFi long-reads at a median depth of 92-fold with a median read N50 of 18.7 kb and at least 92.79% of bases at Q30 or higher in every dataset (Supplementary Table S1). Together with Hi-C data for seven wild species and the Omni-C-scaffolded ‘Kerman’ reference^20^ for *P. vera*, we produced 38 chromosome-scale, haplotype-resolved assemblies spanning 420 Mb (*P. mexicana*) to 552 Mb (*P. vera* ‘Golden Hills’) (Supplementary Table S2). BUSCO completeness against eudicotyledons_odb12 (n = 2,805) had a median of 98.8% across the 38 haplotypes with 36 at or above 97.6% complete (Supplementary Table S3).

We then examined telomere integrity and sequence gap distribution (Extended Data Fig. 1) and quantified them across all 38 haplotypes (Supplementary Table S4). Wild species haplotypes were highly contiguous, reflecting Hi-C-integrated assembly for most species, with most carrying zero to five gaps per chromosome and a few lacking canonical telomeric repeats, confirming near-telomere-to-telomere (T2T) quality for wild species. *P. vera* cultivar haplotypes showed somewhat higher gap counts (ranging from ∼20 to ∼55 in the most fragmented chromosomes). Importantly, gaps were not concentrated in chromosome-terminal satellite arrays composed of tandemly repeated ∼178 bp monomers, with many assemblies having more gaps in non-array regions (Extended Data Fig. 2). Gap density did not differ significantly between array and non-array regions across the 38 haplotypes (paired Wilcoxon signed-rank test, P = 0.24; Extended Data Fig. 2, Supplementary Table S5). Despite the presence of these gaps within arrays, telomere presence at the majority of chromosome ends confirmed that chromosome terminals, where arrays reside, were accurately assembled.

To assess whether assembled satellite array sizes reflect genomic repeat content, we quantified ∼178 bp repeats directly in raw HiFi reads with Tandem Repeat Finder and compared their abundance with that in the corresponding diploid assemblies (Extended Data Fig. 3, Supplementary Table S6). This comparison revealed a strong linear relationship (R² = 0.779, slope = 0.708), indicating that assemblies broadly captured variation in satellite repeat abundance, despite higher estimates in assemblies, consistent with previous comparisons of centromeric satellite abundance in rice^9^. Read-level repeat content varied substantially, ranging from 1.44% in *P. chinensis* to 9.16% in *P. vera* ‘Gumdrop’.

The haplotype-resolved and pan-genomic framework provided additional internal cross-validation of assembly completeness at satellite arrays. In several cases, an array harboring sequence gaps in one haplotype was assembled as a contiguous gap-free sequence in the homologous haplotype of the same and/or different cultivars, allowing the more accurate structure to be validated through comparison. Mapping HiFi reads back to the assembled haplotypes confirmed consistent coverage across most satellite array regions (Extended Data Fig. 4), with localized depletion in some arrays, possibly consistent with known sequencing bias in highly homogeneous tandem repeat blocks^9,22,23^ rather than assembly errors, though we cannot exclude the possibility of mis-phasing or mis-scaffolding. Independent mapping of HiFi and ONT reads in *P*. *integerrima* and *P*. *vera* ‘Gumdrop’ further supported the continuity of megabase-scale satellite arrays (Extended Data Figs. 5a and 6a). Detailed read alignments also supported selected junctions where orientation of monomers changes with or without ITS (Extended Data Figs. 5b,c and 6b,c). Together, the 38 haplotype assemblies constitute the first genus-spanning super-pangenomic resource for *Pistacia* and provide the foundation for all comparative satellite repeat analyses.

### Phased ‘Kerman’ genome reveals haplotype-specific terminal satellite array variation and recurrent strand-orientation switching

We first examined the haplotype genomes of *P*. *vera* ‘Kerman’, the historically dominant female cultivar in California’s pistachio industry. Genome-wide tandem repeat annotation identified two dominant classes: a major peak at ∼178 bp, and short 5 to 9 bp repeats including telomere-like motifs (Fig. 1a–d). The 178 bp family, mostly from 176 to 180 bp, forms the structural basis of the satellite arrays, and its consensus is strongly conserved (Fig. 1c). The residual length variation likely reflects small insertions and deletions that have accumulated among monomers across arrays, particularly near array ends or rearrangement-prone transition regions, where satellite homogenization may be less effective^24–26^.

**Fig. 1.**
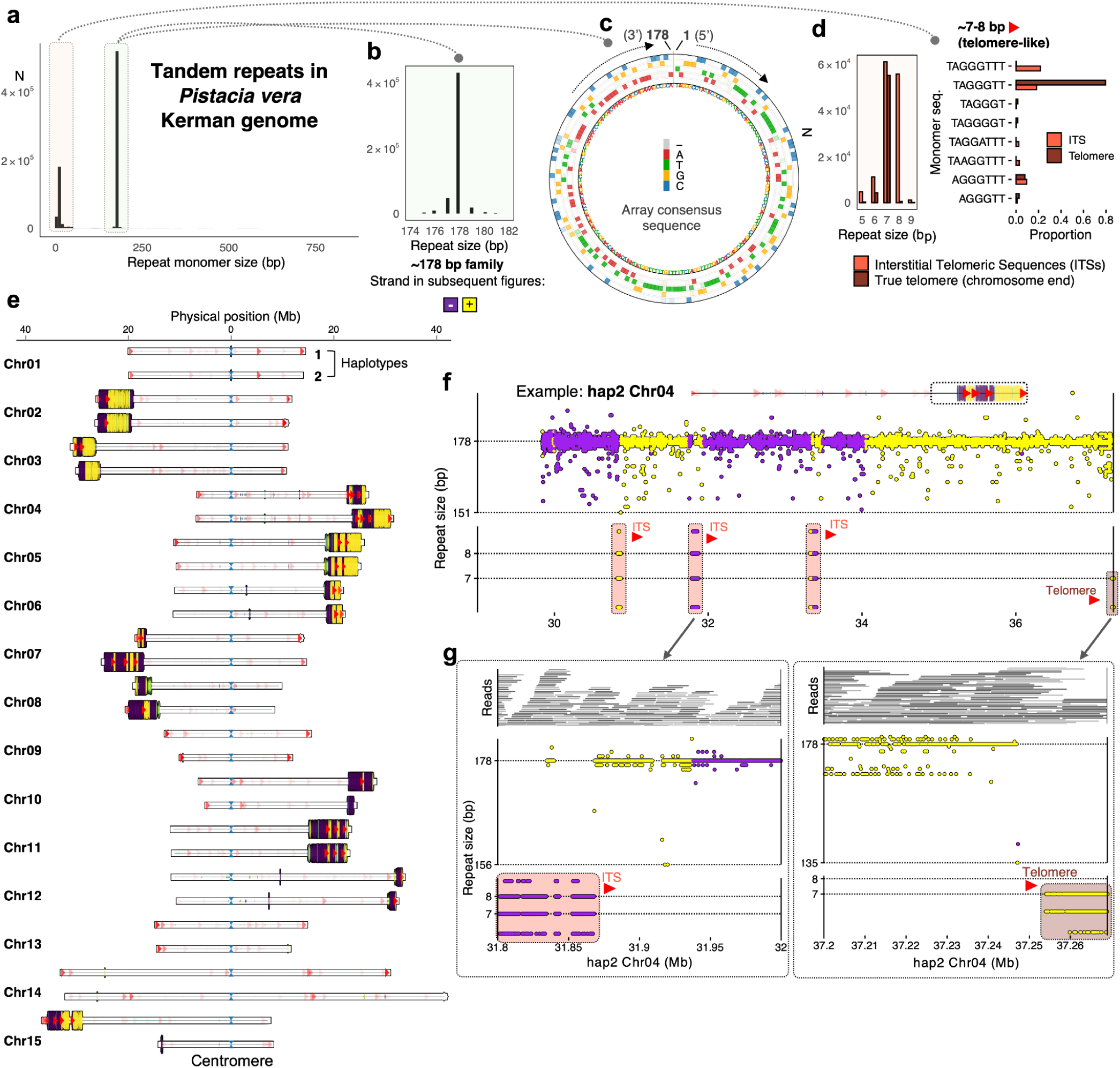
Macro-architecture of *Pistacia vera* ‘Kerman’ satellite arrays: internalized telomeres and megabase-scale inversions. **a**, Genome-wide distribution of satellite monomer sizes in *P. vera* cv. ‘Kerman’, revealing two dominant size classes: ∼178 bp monomers and short 5-9 bp telomere-like repeats. **b,** Zoomed distribution of the ∼178 bp monomer family (174–182 bp). In subsequent panels, plus-and minus-strand monomers are shown in yellow and purple, respectively. **c**, Circular heatmap of the 178-bp monomer consensus (5 right, 3’ left), showing consensus nucleotides in the innermost ring and alternative bases as a heatmap. **d,** Left: size distribution of the short (5-9 bp) telomere-like monomers, peaking at 7-8 bp. Right: sequence composition comparing terminal telomere repeats (dark red) with interstitial telomeric sequences (ITSs; coral). Relative to the canonical 7 bp chromosome-end repeat (TAGGGTT), ITS monomers tend to gain an extra nucleotide (e.g., TAGGGTTT) and carry characteristic substitutions. **e,** Chromosome-scale map of the ∼178 bp arrays (purple/yellow) and telomere-like repeats across both haplotypes of all 15 Kerman chromosomes, aligned at centromeres. Red triangles mark canonical telomeres and the ITS tracts embedded within arrays; telomere-repeat density is shown as a heatmap. Chr01, Chr09, Chr13 and Chr14 lack arrays. f, Detailed view of one large terminal array (hap2 Chr04), plotting repeat monomer size against chromosomal position. The ∼178 bp monomers (purple/yellow) span the array, while three internal ITS tracts (6-9 bp; orange boxes, red arrowheads) and the distal telomere appear in the lower 7-8 bp track. g, Two enlarged views of HiFi read alignments across structural boundaries within the same array: an internal ITS junction (∼31.8-31.9 Mb), where strand orientation flips within the array, and the distal array-telomere interface (∼37.24-37.27 Mb), where ∼178 bp monomers give way to canonical telomere repeats.

We mapped these 178 bp monomers across both haplotypes of all 15 chromosomes and found that satellite arrays were terminally localized on 11 chromosomes, Chr02–Chr08, Chr10–Chr12, and Chr15, but were absent from Chr01, Chr09, Chr13, and Chr14 in both haplotypes (Fig. 1e). This distribution matches the published consensus haploid chromosome-scale ‘Kerman’ reference genome assembly^20^, while haplotype-level assemblies resolved haplotype-specific variation in array size, repeat density, and monomer strand orientation (Fig. 1e,f).

Among the short repeats, we found 7 to 8 bp motifs resembling the canonical plant telomeric repeat ‘TTTAGGG’ both at chromosome termini and inside array interiors (Fig. 1d–f). The internal tracts are interstitial telomeric sequences (ITSs). Relative to terminal telomeres, they are degraded, with base substitutions and frequent single-nucleotide insertions within the repeat motif, the pattern expected once telomeric repeats become internalized at rearrangement junctions in animal and plant genomes^27–29^.

ITS tracts coincided with boundaries between monomer blocks of opposing strand orientation (Fig. 1e,f), despite many cases of orientation switches lacking detectable ITSs. We confirmed these boundaries at single-read resolution: HiFi alignments spanning array-ITS junctions show sharp transitions between forward- and reverse-strand blocks exactly where ITS tracts sit (Fig. 1f,g). Whether ITSs participate in these rearrangements or are retained passively at their junctions is not resolved here, but the architecture supports a model in which inversion-coupled duplication carries telomeric repeats from chromosome ends into array interiors, where they subsequently decay. Once internalized, these telomeric sequences may also be spread through subsequent duplication and rearrangement of ITS-containing segments. Comparing the two ‘Kerman’ haplotypes revealed differences in total array size, orientation pattern and ITS density at almost every array-bearing chromosome (Fig. 1e). Structural turnover of this magnitude within one diploid individual parallels what has been reported for maize knob loci across inbred lines, for centromeric arrays between *Arabidopsis* accessions, and for ape subtelomeric heterochromatins^7,10,17^.

Because megabase arrays of 150 to 180 bp monomers are the defining feature of many plant centromeres, we tested directly whether the terminal satellite arrays are centromeric. We raised a polyclonal antibody against *Pistacia* CENH3 and identified CENH3-binding sites using CUT&RUN in *P. vera* ‘Golden Hills’ (Extended Data Fig. 7). CENH3 domains formed a single core region per chromosome at positions distinct from the terminal satellite arrays, and we transferred these positions to the ‘Kerman’ haplotypes by synteny (Fig. 1e). The terminal arrays are therefore not CENH3-defined functional centromeres, indicating that their dynamics are unlikely to be driven by centromeric kinetochore function.

### Mutation accumulation and two duplication modes shape terminal satellite array architecture

To examine the mutational processes and duplicative mechanisms shaping dynamic terminal satellite arrays, we analysed the ∼178 bp monomers directly, using ‘Kerman’ hap2 chromosome 7 and its ∼40,000 monomers as the worked example. Pairwise identity heatmaps in 10 kb windows showed that most monomer pairs within an array share very high similarity, consistent with rapid recent expansion (Fig. 2a–b). The identity landscape nonetheless varied among chromosomes and between haplotypes, particularly in the off-diagonal blocks of near-identical monomers, which distinguish one array from another like a fingerprint (Fig. 2a).

**Fig. 2.**
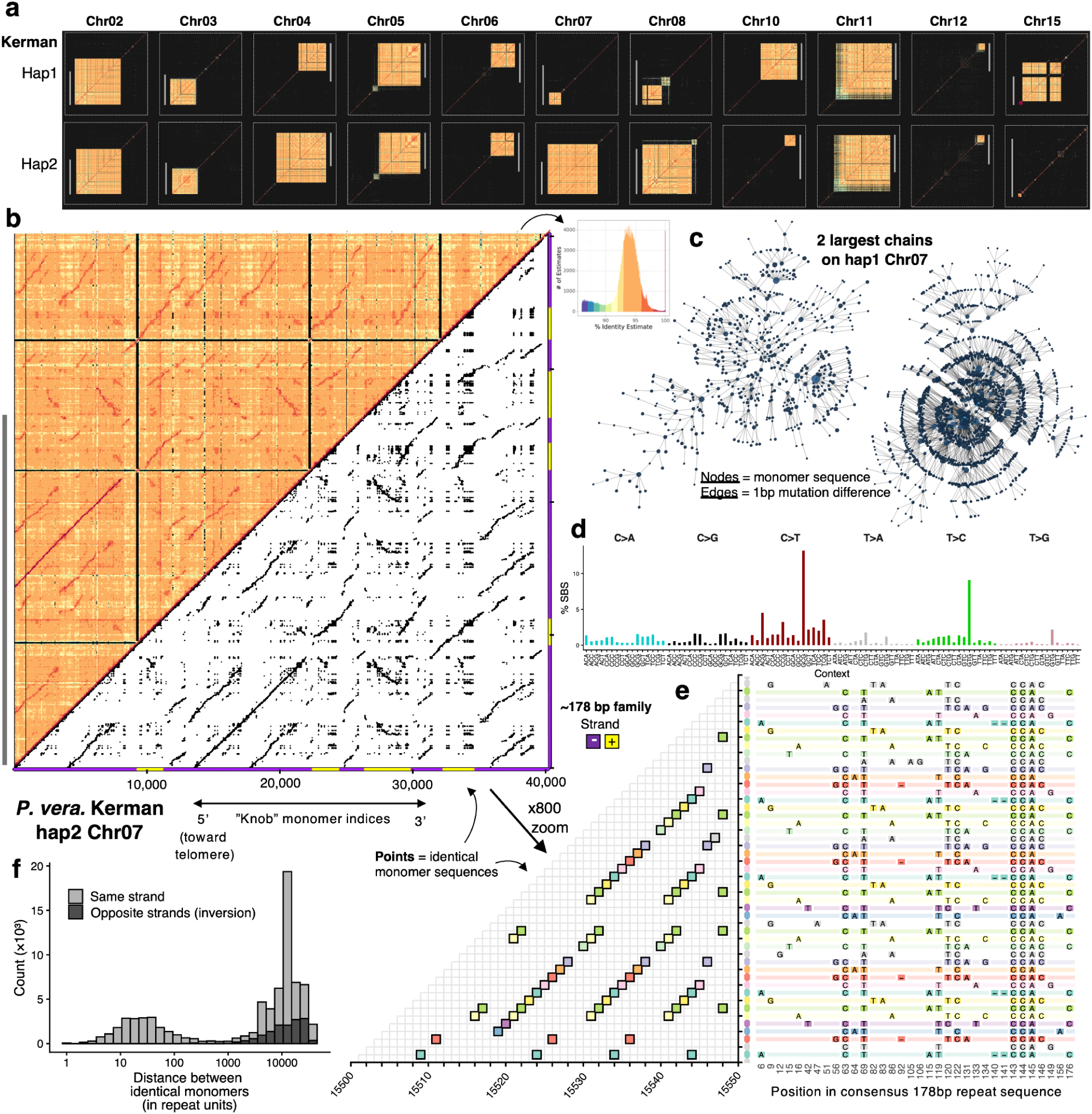
Mutational and duplication landscape of satellite arrays in *Pistacia vera*’Kerman’. **a**, Self-identity heatmaps for all 11 array-bearing chromosomes in both haplotypes of ‘Kerman’, each cropped to its array. Scale bars, 5 Mb. **b,** Integrated view of the hap2 Chr07 array (∼40,000 monomers), with indices running 5’ (toward the telomere) on the left to 3’ on the right. Upper triangle: sequence-identity heatmap showing broad on-and off-diagonal blocks of internal similarity (inset: distribution of percent-identity estimates). Lower triangle: every pair of identical monomers plotted as a point, capturing short-range stepped chains and long-range duplications. Purple/yellow margin bars indicate strand orientation (-/+) of ∼178 bp monomers. **c,** Single-step mutation networks for the two largest monomer chains on hap1 Chr07; nodes are distinct monomer sequences and edges join sequences differing by one nucleotide. Each network is dominated by a few large, densely connected hubs surrounded by smaller peripheral components, consistent with expansion of dominant monomers followed by stepwise divergence. **d,** Single-base substitution spectrum in trinucleotide context for one-step differences against consensus monomer, normalized to the trinucleotide composition of the 178 bp consensus. The spectrum is dominated by C>T transitions, with a secondary T>C peak. **e,** x800 zoom of a region from b. Left: the identical-pair dot plot, where stepped diagonal runs mark blocks of consecutive monomers duplicated as a unit. Right: the corresponding monomers aligned to the 178 bp consensus, showing the shared substitutions that define each duplicated block (row colors match the points at left). f, Distance (in repeat units) between identical monomer pairs on hap2 Chr07, on a log-scaled x-axis, split into same-strand (light gray) and opposite-strand (dark gray) pairs. The distribution is bimodal: a short-distance mode of same-strand pairs (local tandem duplications) and a long-distance mode that includes the opposite-strand pairs, marking inversion-associated duplications.

Two patterns were visible in the same array (Fig. 2b). The first is step-chain duplication: main-diagonal runs of high sequence identity in close tandem, in which multi-monomer blocks of typically 3–50 repeat units have been copied repeatedly into nearby positions, producing higher-order repeat (HOR)–like local chains whose similarity decays progressively with genomic distance (Fig. 2b; Extended Data Fig. 8). Single-step mutation networks provided an independent view of the same process, with large components radiating from high-frequency hubs, marking bursts of amplification, and peripheral branches indicating subsequent divergence (Fig. 2c). Analysing one-step differences from the consensus in trinucleotide context revealed a pronounced C-to-T bias (Fig. 2d), the signature of cytosine deamination, consistent with the heavily methylated, transcriptionally silent state typical of repetitive DNA and with the high CpG methylation we measured across both terminal satellite arrays and CENH3 domains (Extended Data Fig. 7c). Zoomed alignment of representative HOR-like blocks confirms block-level amplification rather than single-monomer duplication: duplicated blocks preserve shared variants, while private substitutions within individual copies record divergence since duplication (Fig. 2e). Intra-array tandem duplication is therefore the major source of new monomer copies, as concluded for centromeric satellite arrays in *Arabidopsis*^7^, and its stepped, same-strand geometry is that expected of break-induced replication (BIR).

The second pattern appears in the spatial distribution of identical monomer pairs (Fig. 2b,f). Same-strand identical pairs are periodically enriched at specific repeat-unit distances, consistent with repeated local duplication of multi-monomer blocks, whereas opposite-strand pairs occupy a distinct mode at much longer distances. Local duplication therefore operates within a strand, while a separate process redistributes related blocks across long stretches of the array. We hypothesize that breakage-fusion-bridge (BFB) cycling may contribute to this long-range remodeling, potentially explaining the inverted duplications and their ITS-associated junctions (Fig. 1e–g).

Identity heatmap, mutation network, HOR array architecture and pair-distance distribution therefore converge on one layered landscape (Fig. 2a–f): two primary structurally distinct duplication modes build terminal satellite arrays while point mutation progressively diversifies each duplicated copy.

### Pan-genomic landscape of terminal satellite arrays across 16 *P*. *vera* haplotype assemblies

Extending the analysis to all 16 *P. vera* haplotypes showed that satellite arrays occur on the same 11 chromosomes in every haplotype and are absent from Chr01, Chr09, Chr13 and Chr14 throughout (Fig. 3a). Which chromosomes carry arrays was therefore established before these cultivars diverged, paralleling the uneven but conserved distribution of satellite loci in maize and poplar^1,10,15^.

**Fig. 3.**
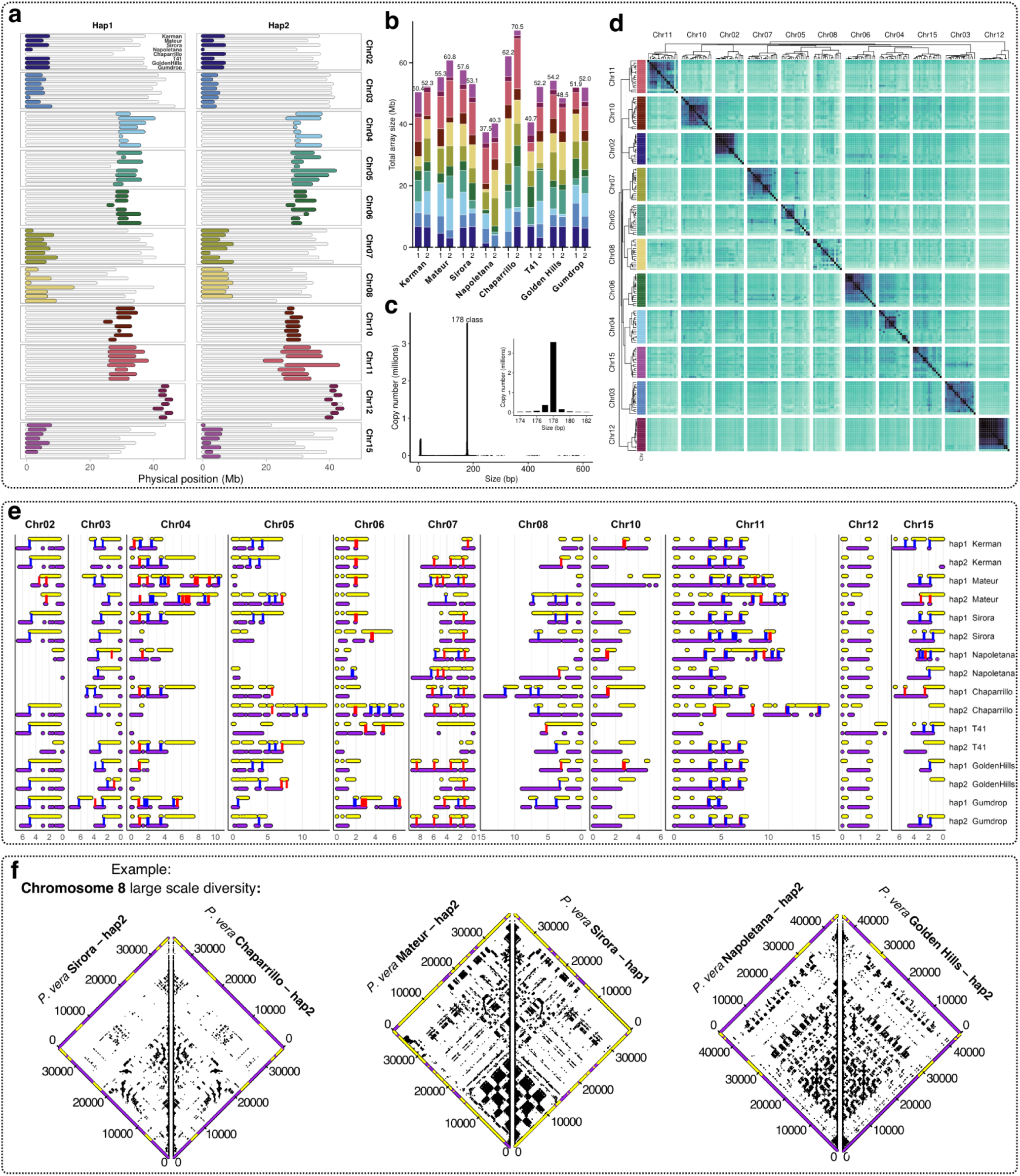
Pan-genomic distribution and structural dynamics of satellite arrays across 16 *P. vera* haplotype assemblies. a, Chromosome-scale distribution of ∼178 bp satellite arrays across all 16 haplotype assemblies of eight *P. vera* cultivars (Kerman, Mateur, Sirora, Napoletana, Chaparrillo, T41, Golden Hills, and Gumdrop) in the pan-genome. Chromosomes without arrays (Chr01, Chr09, Chr13, and Chr14) are excluded. Bars are colored by chromosome; within each chromosome the eight cultivars are shown as separate lanes. **b,** Total array content per haplotype (Mb), stacked by individual chromosomes (colors as in a). Totals range from ∼37.5 to ∼ 70.5 Mb, showing substantial variation between cultivars and between haplotypes within the same cultivar. **c,** Genome-wide array monomer-size distribution across the pan-genome (copy number versus monomer length, all 16 assemblies), illustrating the predominance of the ∼178 bp monomer class and the extent of length variation among individual repeat units (176-180 bp), centered on 178 bp, with minor 177 and 179 bp variants. **d,** PanKmer similarity matrix of array sequences from all 16 haplotypes, hierarchically clustered (dendrograms, top and left). The strong block-diagonal structure shows that sequences group by chromosome of origin, consistent with chromosome-specific ancestral origins and concerted evolution within each chromosomal lineage. **e,** Pan-genomic chromosome-scale visualization of structural dynamics within arrays, showing pervasive and punctuated orientation switching events. Interstitial telomeric sequences (ITSs) embedded within array interiors are shown in red for positive and blue for negative orientations, marking junctions associated with large-scale inversions and duplications. Purple and yellow denote the two strands (-/+). **f**, Comparative view of array structure on chromosome 8 across five *P. vera* cultivar haplotypes (Sirora hap2, Chaparrillo hap2, Mateur hap2, Napoletana hap2, and Golden Hills hap2), demonstrating that genetically distinct cultivars share conserved, near-identical array structural patterns along this chromosome, consistent with array assemblies and conservation of array architecture.

Array size, by contrast, varied extensively among chromosomes, haplotypes and cultivars (Fig. 3a,b), and the expanded fraction was dominated by the same 178 bp class rather than by unrelated repeats (Fig. 3c). In satellite array-rich haplotypes, arrays approached 38% of an individual chromosome (Supplementary Table S7). Despite some extent of chromosome length variation independent of satellite arrays, the strong positive association between array size and chromosome length on most array-bearing chromosomes (R²adj = 0.66 to 0.95 on nine of eleven chromosomes; slope ≈ 1) indicates that expansion and contraction of these arrays contribute substantially to chromosome-length variation among *P*. *vera* haplotypes (Extended Data Fig. 9). Differences between homologous haplotypes within one cultivar were as large as differences between cultivars (Fig. 3a,b). Because *P. vera* is dioecious and outcrossing, the two homologs of a cultivar descend from different parental lineages, so this asymmetry records turnover between parental genomes. Such megabase-scale homolog asymmetry could in principle affect meiotic pairing^30,31^, a constraint possibly relaxed in commercial pistachio, which is propagated by grafting.

Pan-kmer profiles of the arrays revealed strong chromosome-level clustering: in most cases, arrays on the same chromosome shared a distinctive k-mer composition that sets them apart from arrays on other chromosomes (Fig. 3d). While this pattern supports assembly robustness, it could be explained by chromosome-specific expansion from a common ancestral progenitor sequence, likely reinforced by concerted evolution that continuously homogenizes monomer sequences within each chromosomal lineage over time. Strikingly, this chromosome-level k-mer identity persisted even across haplotypes that differed dramatically in array size and organization (Fig. 3a,b).

A strand-aware structural analysis across the 16 haplotypes revealed extensive orientation switching between forward- and reverse-strand monomer blocks (Fig. 3e). Although many orientation switches lacked detectable ITSs, ITS tracts were predominantly located near orientation-switching boundaries. These orientation mosaics varied extensively among chromosomes, haplotypes, and cultivars, indicating that inversion-associated rearrangements are a recurring feature of satellite array evolution. Notably, orientation structure was more conserved in the chromosome-proximal than the telomere-proximal regions of an array, suggesting much of the haplotype-specific size variation at the distal edge. Chr12 was the exception, retaining a near-constant orientation structure and unusually similar k-mer profiles across haplotypes (Fig. 3d,e), consistent with a recent expansion that has not yet accumulated further switches. These orientation-switching mosaics acted as haplotype-specific structural fingerprints of satellite array history (Fig. 3e). On Chr08, the two ‘Sirora’ haplotypes showed highly divergent architectures, whereas ‘Sirora’ hap2 and ‘Chaparrillo’ hap2 shared a nearly identical orientation pattern; the corresponding hap1 arrays showed additional telomere-proximal expansion (Fig. 3f). Similarly, ‘Mateur’ hap2 and ‘Sirora’ hap1 differ mainly by telomere-proximal expansion (Fig. 3f). These examples indicate that arrays can preserve inherited structural configurations while also accumulating recent haplotype-specific expansions, particularly near the telomere-proximal edge. Furthermore, recovering the same mosaic from independently assembled, genetically distinct cultivars is also the strongest available evidence that these arrays are assembled correctly.

Two layers of satellite array evolution therefore run at different speeds. Array size, orientation mosaic and ITS placement turn over between the two homologs of a single tree and between cultivars, while the k-mer profiles of monomer sequence in those arrays stays chromosome-specific across all 16 haplotypes (Fig. 3d,e). The two layers are visible together only in phased genomes from the same individuals. *Arabidopsis thaliana* centromeres show the reverse arrangement, with large-scale architecture conserved while internal satellite sequence turns over rapidly^7^.

### Genus-level *Pistacia* super-pangenome reveals an ancient origin and lineage-specific dynamics of terminal satellite arrays

To examine the evolutionary history of terminal satellite arrays beyond *P*. *vera*, we generated a reference-quality *Pistacia* super-pangenome comprising 38 haplotype-resolved genomes. Genome-wide pan-k-mer clustering recovered clear species-level structure, with *P*. *vera* haplotypes forming a group distinct from wild species (Extended Data Fig. 10). Because k-mer presence-absence profiles capture shared genomic content rather than explicit evolutionary history, and are particularly sensitive to repetitive DNA turnover, we also inferred a haplotype-level phylogeny from 2,078 single-copy BUSCO genes shared across all 38 haplotypes (Fig. 4a).

**Fig. 4.**
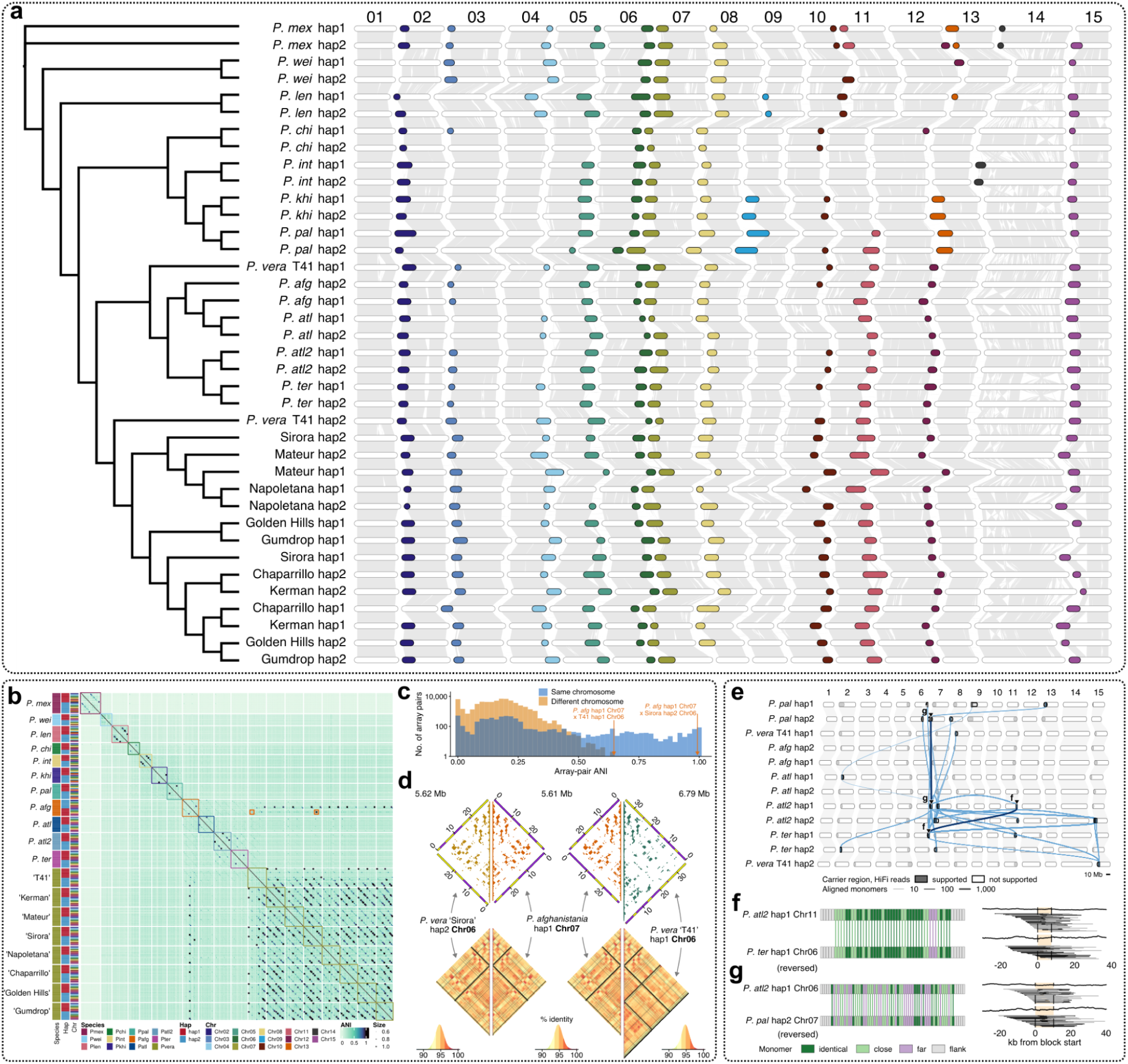
**Evolutionary history of satellite arrays across the genus *Pistacia.* a,** Arrays across 38 Pistacia haplotype assemblies ordered by the species tree (left). Each row represents a haplotype, with 15 chromosomes (gray bars) aligned on a common scale. Chromosome-colored capsules denote arrays, scaled by size; gray ribbons indicate intergenomic synteny. Array number, size and position vary across lineages. Chr01 lacks detectable arrays, whereas Chr09, Chr13 and Chr14 carry arrays predominantly in wild lineages. **b,** Pairwise k-mer-based identity among 368 arrays, ordered as in a. Symbol size and color indicate ANI; side bars identify species/cultivar, haplotype and chromosome. Boxes group arrays by species/cultivar; orange boxes highlight two unexpectedly similar non-homologous chromosome pairs examined in **c** and **d**. **c**, Pairwise identity distributions for arrays on the same (blue) or different (orange) chromosomes. Orange arrowheads mark the two outliers boxed in b: *P. afghanistania* hap1 Chr07 and *P. vera* ‘Sirora’ hap2 Chr06 or ‘T41’ hap1 Chr06. **d,** Interchromosomal array sharing among these three arrays. Upper: patterns of identical monomer pairs with pair counts. Lower: self-identity heatmaps and distributions of 1 kb window identities. **e,** Largest shared-block set (MS001), spanning 19 arrays across 12 haplotypes. Chromosomes are drawn to scale (10 Mb); gray shapes denote arrays, and gray bands connect corresponding chromosomes, not gene-based synteny. Light-blue curves connect copies of 1,798 shared blocks, with widths proportional to aligned monomer counts; all carriers form one connected set. Selected blocks (dark blue, arrowheads) are detailed in **f** and **g. f,g**, Monomer-level alignments of blocks shared between *P. atl2* and *P. ter* (f) or P. pal (g), colored by divergence (identical, ≤5 bp or >5 bp). HiFi read depth and alignments across each copy (±30 kb) are shown; dark reads span a block boundary by ≥5 kb on both sides. All four copies have read support.

The phylogenetic mapping revealed that satellite arrays were present in every species in the genus, including the most basal lineage, *P. mexicana* (Fig. 4a). The ∼178 bp class therefore predates the diversification of the genus (crown age 15.68 Ma; stem age ∼37.6 Ma)^32–34^, placing its origin approximately 20 million years ago or earlier, consistent with an ancestral chromosomal element rather than a lineage-specific derived feature. This contrasts with hybrid aspen satellite arrays, which arose from a lineage-specific retrotransposon within *Populus*^15^. Despite this history of ancestral conservation, satellite arrays turned over dramatically in lineage-specific manner. The sister taxa *P*. *palaestina* and *P*. *khinjuk* independently acquired large arrays on Chr09 and Chr13 that exhibited distinct expansion history based on orientation structure and were absent or minimal in other species, pointing to massive recent lineage-specific array amplification events (Fig. 4a; Extended Data Fig. 11). Conversely, we also found multiple lineage-specific loss of arrays to be the most parsimonious across the phylogeny, for example, Chr05 in *P*. *chinensis* and Chr02 in *P*. *weinmannifolia*. Chr09, Chr13 and Chr14 carried arrays mainly in wild lineages, while Chr01 lacked detectable arrays in every haplotype. Together, these gains and losses demonstrate that individual chromosomal arrays can turn over rapidly within lineages even while the satellite class itself is maintained across the genus.

All-against-all kmer-based identity among the 368 satellite arrays tested whether homogenization is confined within a species or certain lineage (Fig. 4b; Extended Data Fig. 12). In most chromosomes, arrays had higher similarity within a species, although the extent of similarity between haplotypes, species, and lineages varied markedly by chromosome, suggesting rapid and independent expansion in each array (Fig. 4b; Extended Data Fig. 12). The distribution of pairwise identities, split by whether two arrays come from the same or different chromosomes, showed that same-chromosome pairs spanned a wide identity range, whereas different-chromosome pairs were limited to mostly 0.5 identity (Fig. 4c). Notably, two pairs of non-homologous chromosomes from different species reached identity comparable to same-chromosome pairs, for example, *P. afghanistania* hap1 Chr07 against *P. vera* ‘Sirora’ hap2 Chr06 and against ‘T41’ hap1 Chr06 (Fig. 4c). Compared directly, these arrays shared not only monomer composition but duplication architecture (Fig. 4d, with *P. afghanistania* hap1 Chr07 drawn twice at the center so each comparison reads as a mirror pair). The internal pattern of identical monomer pairs, which records how an array was expanded, is closely matched between *P. vera* ‘Sirora’ hap2 Chr06 and *P. afghanistania* hap1 Chr07, and matched over roughly two thirds of the array between *P. afghanistania* hap1 Chr07 and *P. vera* ‘T41’ hap1 Chr06; the 1 kb window identity heatmaps show the same correspondence. Independent expansion from a shared ancestral monomer seed would homogenize sequence but would not reproduce the arrangement of duplication events, so shared architecture across non-homologous chromosomes of different species is most simply explained by exchange of array segments between chromosome ends. Because these chromosomes belong to different species, the shared segments most likely crossed species boundaries through past hybridization, making them genomic fossils of introgression between *Pistacia* lineages.

To examine interchromosome sequence sharing at monomer resolution, we identified collinear monomer blocks and classified their occurrences by chromosome, haplotype, and species (Extended Data Fig. 13). Across the super-pangenome, 183,867 block connections occurred between different chromosomes, including 137,489 between different accessions or species (Extended Data Fig. 13). The largest connected group, MS001, comprised 1,798 blocks linking 19 arrays across eight chromosomes and nine haplotypes from four species (Fig. 4e). Most blocks connected different chromosomes (1,198 of 1,798), with cross-species sharing dominated by *P*. *atlantica* and *P*. *terebinthus* (1,159 of 1,289 blocks). Two representative blocks spanning 42 and 58 monomers retained conserved monomer order between non-homologous chromosomes of different species, including identical and nearly identical monomer pairs (Fig. 4f,g; Extended Data Fig. 14). HiFi reads supported 139 of 143 block-carrier regions, including both boundaries of the four representative copies (Extended Data Figs. 13f and 14d,h), supporting their assembly accuracy. These conserved blocks suggest historical sharing of satellite-array segments, potentially through interchromosomal exchange following hybridization between species.

Consistent with this pattern, satellite arrays exhibited increased sequence similarity among non-homologous chromosomes within genomes, contrasting with genome-wide patterns of chromosome homology (Extended Data Fig. 15). Arrays also showed extensive variation in monomer orientation across species and haplotypes, consistent with recurrent rearrangement and amplification (Extended Data Figs. 11, 16). Together, these findings suggest that *Pistacia* terminal satellite arrays have undergone extensive lineage-specific gain, loss, amplification, and rearrangement, accompanied by interchromosomal sequence sharing, despite their shared ancient origin.

### Local expansion caught in the act and conserved sequence divergence of satellite array monomers

To observe local satellite array expansion directly, we compared two near-identical Chr15 arrays from different cultivars: ‘Sirora’ hap1 and ‘Gumdrop’ hap2 (Fig. 5a). The vast majority of monomers were shared (Fig. 5a, left), but each haplotype carried cultivar-unique monomers that mapped to discrete blocks identifying the sites of recent local expansion (Fig. 5a, middle). Zooming into one such block revealed a striking nested-duplication architecture, a contiguous ∼16-monomer block in ‘Sirora’ hap1 had been duplicated in tandem to form two adjacent blocks, with further small duplications nested inside (Fig. 5a, right). This caught-in-the-act view directly visualizes the iterative, HOR-level expansion process between different genomes, inferred from the step-chain heatmap signature in ‘Kerman’ (Fig. 2b,e).

**Fig. 5.**
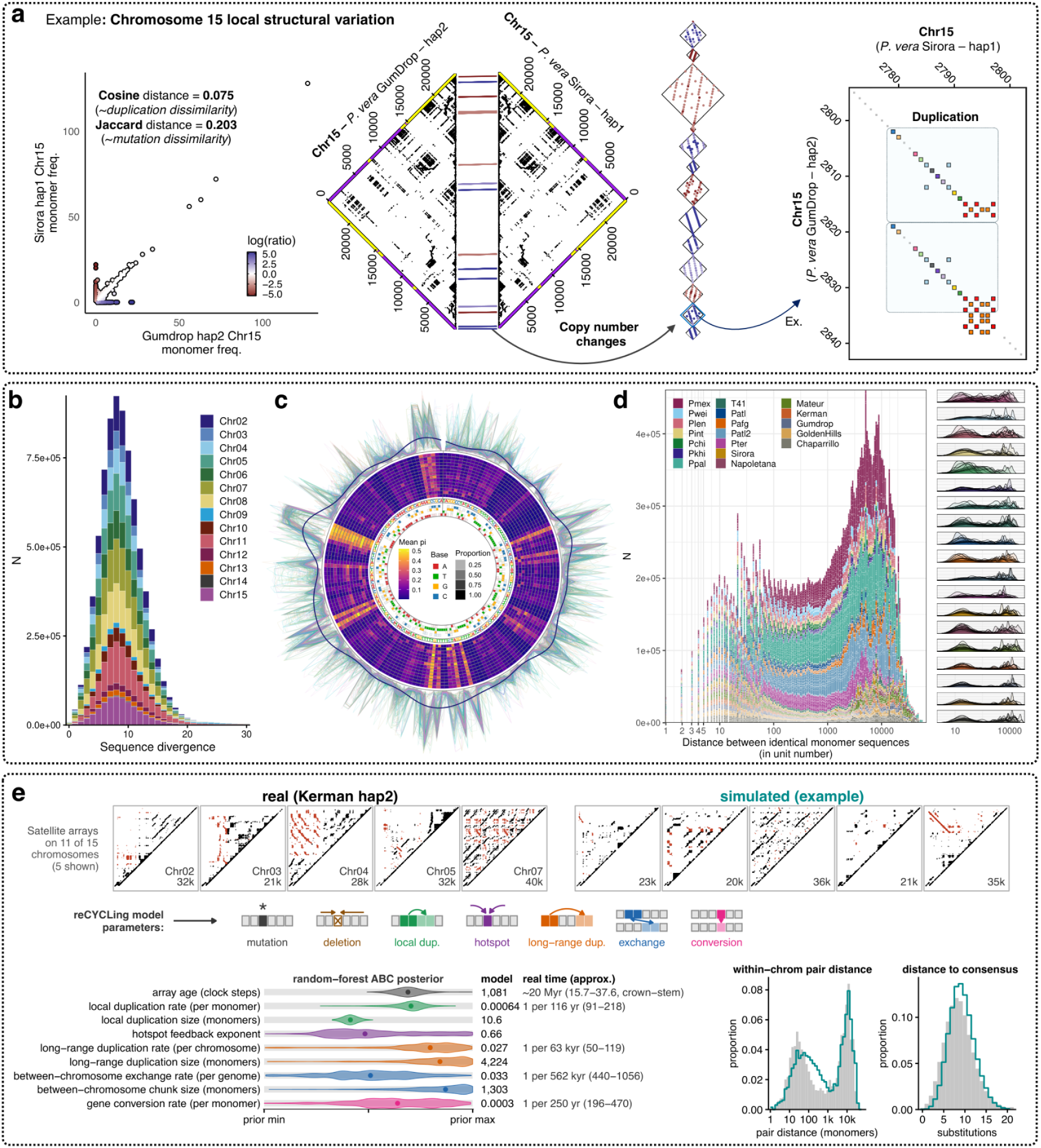
Microscale structural variation, sequence divergence, and simulation of satellite monomers across the *Pistacia* super-pangenome. a, Microscale array expansion on Chr15 in *P. vera* ‘Sirora’ hap1 and ‘Gumdrop’ hap2. Left: per-monomer frequencies in both haplotypes, colored by log frequency ratio. Cosine distance (0.075) measures abundance differences (≈ duplication dissimilarity); Jaccard distance (0.203) measures differences in distinct monomer sets (≈ mutation dissimilarity). Center: mirrored dot plots of identical-monomer pairs, with a central track showing copy-number changes (red/blue). Right: enlarged region resolving a discrete tandem duplication distinguishing the haplotypes. **b,** Distribution of Levenshtein distances between ∼8 million refined monomers and their corresponding chromosome-specific consensus sequences across all 38 Pistacia haplotypes, stacked and colored by chromosome. Most distances cluster around 8-9, indicating limited monomer divergence. **c,** Circular view of per-position variation across the 178 bp monomer consensus. From outside inward: genome-wide mean nucleotide diversity () as a radial profile, per-chromosome heatmap, and nucleotide composition (consensus and alternatives; A/T/G/C) in inner rings. **d,** Distances between identical-monomer pairs (monomer units; log-scaled x-axis), stacked and colored by species. The bimodal distribution reflects short-range (local tandem) and long-range duplications. Right: species-specific distributions, with one trace per chromosome, showing lineage-specific patterns. **e,** Simulated array evolution reproduces structural patterns observed in terminal arrays. Top: identical-monomer heatmaps of real and simulated arrays (black, same orientation; red, inverted pairs). Middle: seven mechanisms implemented in reCYCLing (Methods). Bottom left: posteriors for nine fitted parameters (gray bars, prior ranges; violins, posterior densities; circles, medians). Approximate real-time rates are inferred by anchoring fitted array age to the Pistacia crown age (∼20 Mya), without assuming an external substitution rate. Bottom right: observed (gray) and simulated (teal) distributions of identical-pair distance and divergence from array consensus, illustrating summary statistics used for ABC parameter estimation.

Distances from each of approximately 8 million refined monomers to its array consensus, pooled by chromosome across all 38 haplotypes, showed a strikingly compact divergence landscape (Fig. 5b). A narrow distribution with a single peak at ∼7-9 bp divergence, rather than the broad continuum expected from purely neutral drift on an old satellite, could reflect either time-limited divergence or a steady state between duplication of near-identical copies and homogenization^35^.

Despite sequence divergence, the consensus 178 bp monomer was conserved across all array-bearing chromosomes, with modest per-position alternative-nucleotide frequencies (Fig. 5c; Extended Data Fig. 17). More striking was the pattern of high nucleotide diversity (π) positions (Extended Data Fig. 18): the positions with elevated diversity were largely shared across chromosomes, suggesting that local sequence properties, rather than chromosomal context, contribute to this variation. These positions were roughly periodic along the monomer, although less distinctly than ∼10 bp periodicity associated with nucleosome rotational positioning in *Arabidopsis* CEN178^36^. This shared diversity pattern may largely reflect sequence-context-dependent mutation biases, rather than requiring functional or structural constraints at specific positions within the monomer.

Extending the identical-pair distance analysis to the full super pan-genome (Fig. 5d) confirmed that the two-mode duplication architecture: local tandem amplification plus long-range, inversion-coupled duplication, is a general feature of satellite arrays. Per-sample breakdown (Fig. 5d, right) revealed species- and chromosome-specific differences in short-versus-long-range pair levels.

To ask whether a small set of mechanisms can account for this architecture, we fitted a forward-time simulation model of satellite array evolution (reCYCLing; Methods) to the arrays of *P. vera* ‘Kerman’ hap2 (Fig. 5e). The model starts each array as identical copies of one ancestral 178 bp monomer (at sizes drawn from a broad prior for inference, and at the observed sizes for the simulations shown in Fig. 5e) and evolves it under local (tandem) duplication, long-range duplication within a chromosome, duplicative exchange between chromosomes, feedback that concentrates duplication on already abundant monomer families (hotspot feedback), single-monomer gene conversion and a substitution clock. Fitted by approximate Bayesian computation with random forests (ABC-RF), the model produced arrays whose identical-monomer fingerprints resembled the real ones and recovered both the bimodal distance distribution between identical monomers and the compact divergence from consensus (Fig. 5e), supporting multiple modes of duplication in shaping these arrays. Anchoring the fitted array age to approximately 20 million years converts the fitted rates to years (Methods): across the arrays of a genome, this places one local duplication every ∼116 years, one gene-conversion event every ∼250 years, one long-range duplication every ∼63 thousand years and one between-chromosome exchange every ∼560 thousand years (Fig. 5e). Together, these estimates are consistent with a continuously churning system in which some part of the arrays is recopied or overwritten every century or two, while block rearrangements recur on timescales short relative to speciation in the genus.

## Discussion

Satellite arrays can occupy a substantial portion of genomes across diverse taxa, yet their biological significance or evolutionary history remain poorly understood. In this study, using a high-quality *Pistacia* super-pangenome, we characterized 368 chromosome-terminal satellite arrays across 38 haplotypes at monomer resolution, capturing fine-grained evolutionary dynamics of the terminal array. These arrays were present across all sampled lineages in *Pistacia* and their ∼178-bp monomer sequences were strongly conserved, suggesting that this satellite family predates the diversification of *Pistacia*. CUT&RUN profiling of CENH3 revealed single CENH3-peaks in the middle of each chromosome, indicating that the terminal arrays are unlikely to be primarily centromeres. Strikingly, these arrays exhibit substantial variation in internal structure, chromosomal distribution and size, which varies in megabase scale, suggesting unique evolutionary dynamics operating in these arrays.

Monomer-resolved analyses revealed two prominent structural signatures: long-range inverted blocks frequently associated with interstitial telomeric sequences (ITSs) and recurrent local tandem duplications. These signatures suggest two mechanisms underlying array expansion and structural diversification: breakage–fusion–bridge (BFB) cycles and break-induced replication (BIR), respectively (Fig. 6).

**Fig. 6.**
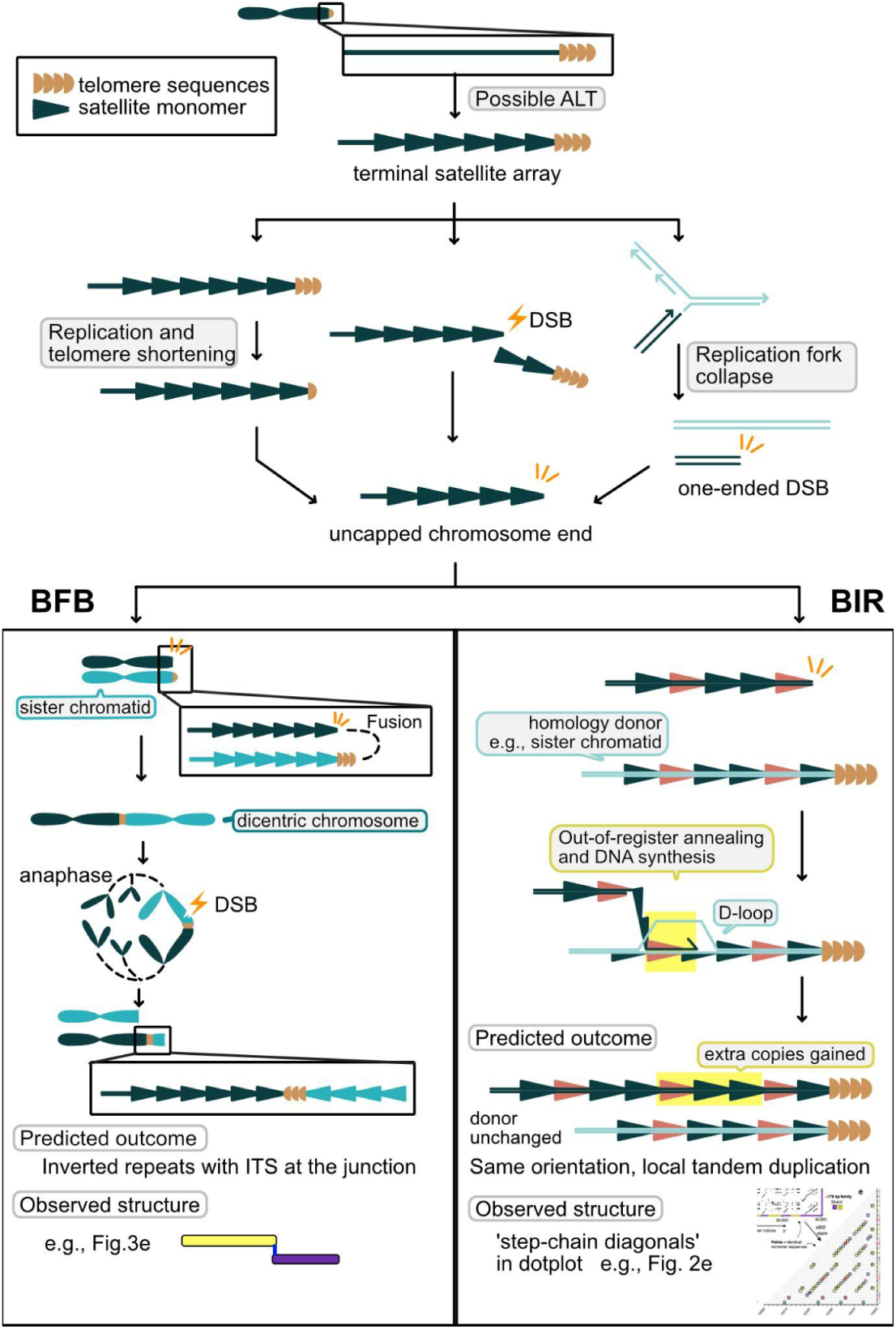
Model of terminal satellite array restructuring in *Pistacia*. Once a chromosome gains a subterminal satellite array (possibly through an ALT-like process in a *Pistacia ancestor*), its end can become uncapped by at least three pathways: telomere shortening during replication, spontaneous DSBs, and replication fork collapse, which is frequent in other satellite repeats including centromere. Uncapped ends can then be processed by two mutagenic repair pathways. **(Bottom Left) BFB cycles**. Uncapped ends fuse, most likely with the sister chromatid, resulting in a dicentric chromosome. When the two centromeres are pulled to opposite poles in the following anaphase, the chromosome breaks, leaving an inverted arrays with telomeric sequence at the junction, as observed in Fig. 3e. **(Bottom Right) BIR**. Uncapped end will be resected and invade another homologous dsDNA, and primes DNA synthesis using the invaded sequence as the template. When the template used was out-of-register position in sister chromatid, tandem duplication (or deletion) will result, consistent with the observed step-chain diagonals and caught-in-act multi-unit duplications and deletion. When a non-homologous chromosome served as BIR template, arrays can be copied from other chromosome, as observed in Fig. 4d.

The first major signature, long-range inverted duplications associated with ITSs, is consistent with BFB cycles, first described by McClintock in maize^37^. BFB starts when chromosome-end protection is compromised, through events such as telomere erosion or a near-terminal double-strand break, prompting sister-chromatid ends to fuse into a dicentric chromosome. Subsequent breakage during anaphase can generate inverted duplications, with telomeric repeats, when retained at fusion junctions, internalized as ITSs (Fig. 6). The extensive occurrence of orientation switches and ITS-associated junctions across the *Pistacia* super-pangenome (Fig. 3e; Extended Data Fig. 11) suggests recurrent chromosome-end restructuring, potentially through BFB cycle. Inversion junctions lacking detectable ITSs may reflect fusion without retained telomeric repeats, subsequent ITS degeneration or loss (Extended Data Fig. 11), or homologous recombination between inverted repeats. Conversely, pre-existing ITSs can also be spread through subsequent duplication and interchromosome exchange, consistent with extensive monomer block exchange between chromosomes, cultivars, and species (Fig. 4e). Thus, ITS-associated junctions may record both primary chromosome-end fusion events and the secondary propagation of their structural segments. Future cytological detection of array-associated dicentric chromosomes and anaphase bridges will provide direct evidence for ongoing BFB activity in *Pistacia*.

The second major signature, local tandem amplification, is consistent with BIR, a homology-directed repair pathway that repairs one-ended double-strand breaks^38,39^. In BIR (Fig. 6), a resected 3′ end invades homology donors such as sister chromatid, initiating DNA synthesis. When the invasion occurs in the out-of-register position, it results in duplication or deletion of intervening monomers while leaving the donor unchanged. High monomer similarity provides numerous potential invasion sites, and recurrent copying could generate the observed same-orientation step-chain diagonals and higher-order repeat (HOR)-like structures (Fig. 2b–f). BIR has been proposed to drive satellite turnover in the centromeres of humans^40^ and *Arabidopsis*^41^. Moreover, sequence conservation across chromosomes could facilitate BIR-mediated copying between nonhomologous chromosome ends, providing a plausible explanation for the interchromosomal sharing of satellite blocks observed in *Pistacia* (Fig. 4d–g).

In addition to BIR, unequal sister-chromatid exchange (USCE) and meiotic unequal crossing over (UCO) offer alternative, non-mutually exclusive mechanisms for tandem repeat expansion and contraction through recombination between misaligned monomers^42,43^. Although meiotic crossing over is generally suppressed in centromeric heterochromatin, recombination is often more frequent toward plant chromosome ends^44–46^, and crossovers have been observed within heterochromatic knobs in maize^47^. Thus, the terminal position of *Pistacia* arrays makes UCO plausible. Without direct recombination measurements within *Pistacia* arrays, the contribution of UCO remains unresolved. Classical reciprocal unequal exchange generates asymmetrically expanded and contracted arrays, without inherently favoring net expansion. Given that deletion-biased repair pathways such as single-strand annealing (SSA) can promote repeat loss, the persistence of megabase-scale arrays suggests the contribution of BIR, which is known to favor duplication over deletion^48^.

Together, local homology-directed expansion via BIR and large-scale chromosome-end restructuring via BFB may have operated iteratively during *Pistacia* satellite evolution (Fig. 6). These processes hint at a potential link between the evolution of terminal arrays and the alternative lengthening of telomeres (ALT), a recombination-dependent pathway of telomere elongation. Signatures of BFB suggest that telomere capping has been repeatedly compromised during *Pistacia* evolution, and BIR is a central mechanism through which ALT re-establish telomere capping by tandemly duplicating subtelomeric and telomere sequences. In yeast ALT active cells, amplification and copying of telomeric and subtelomeric sequences between chromosome ends generate terminal arrays, which go through fast and extensive architectural changes^49,50^. While ALT offers explanation for the origin and evolutionary persistence of the terminal arrays, *Pistacia* genomes retain genes associated with telomere maintenance such as homologs of telomerase reverse transcriptase (TERT) and Ku70/Ku80, leaving whether these arrays participate in recombination-dependent telomere maintenance an open question.

Several evolutionary questions remain unresolved, including how the ancestral monomer and the array originated, to what extent the evolutionary dynamics observed here are shared with terminal satellite arrays in other lineages such as great apes^17,51^, why they occupy only one chromosome end, and whether they bias transmission, as maize knobs can^13^. Particularly, the exceptional size and repetitiveness of these arrays raise the possibility that they could disturb DNA replication or chromosome segregation, potentially contributing to gametic and somatic aneuploidy or embryo abortion and abnormalities. Whether such instability plays any role in agronomically important traits such as pistachio nut blanks and somaclonal variation remains to be investigated^52^.

By resolving array architecture across haplotypes and lineages, the *Pistacia* super-pangenome provides a framework for addressing these questions. More broadly, our findings demonstrate how a deeply conserved satellite family can generate extraordinary chromosome-scale structural diversity through repeated local amplification and large-scale rearrangement, revealing chromosome termini as dynamic substrates for genome evolution.

## Materials and Methods

### Sample collection, DNA extraction, and PacBio HiFi, ONT, and Hi-C sequencing

A total of eight *Pistacia vera* cultivars and ten additional *Pistacia* species were included in this study, comprising *P. terebinthus, P. afghanistania, P. atlantica, P. palaestina, P. khinjuk, P. chinensis, P. integerrima, P. lentiscus, P. weinmannifolia, P. mexicana*. Two accessions were included for *P. atlantica*, one of them being one of the parents of the UCB1 rootstock. For *P. vera* cv. ‘Kerman’, PacBio HiFi sequencing data were obtained from a previously published study^20^. For *P. atlantica* and *P. integerrima*, Hi-C data generated from UCB1 rootstock parents were obtained from a previous study^53^.

For the first sequencing batch, young leaf tissue was collected from another five pistachio cultivars: ‘Mateur’, ‘Sirora’, ‘Napoletana’, ‘Chaparrillo’, and ‘T41’. Samples for ‘Mateur’, ‘Sirora’, and ‘Napoletana’ were collected from female trees, whereas samples for ‘Chaparrillo’ and ‘T41’ were collected from male trees. All samples were obtained from Finca “La Entresierra”, Centro de Investigación Agroambiental “El Chaparrillo” (CIAG), Spain. Leaf tissue was flash frozen in liquid nitrogen immediately after collection, transported on dry ice, and stored at −80 °C until DNA extraction. High molecular weight genomic DNA was extracted using the Circulomics Nanobind Plant Nuclei Kit (Pacific Biosciences, Menlo Park, CA, USA) following nuclei isolation as described by^54^. Purified DNA was shipped to the Gentyane facilities at the French National Research Institute for Agriculture, Food and Environment (INRAE) for PacBio HiFi library preparation and sequencing on the Sequel II platform. For the second sequencing batch, young leaf tissue was collected from two pistachio cultivars, ‘Golden Hills’ and ‘Gumdrop’, and nine *Pistacia* species excluding *P. integerrima*. All samples were collected from female trees at the USDA National Clonal Germplasm Repository: Davis, CA collection. Tissue was flash frozen in liquid nitrogen immediately after harvest, transported on dry ice, and stored at −80 °C prior to DNA extraction. We fractured frozen leaf tissue into small pieces and used approximately one gram for nuclei isolation following the PacBio TissueRuptor disruption procedure and checklist. Isolating nuclei first depletes chloroplast DNA and the polysaccharide and phenolic contaminants that can compromise the integrity and purification of plant DNA during extraction. We then purified high-molecular-weight DNA from the nuclei with the Nanobind Plant Nuclei Big DNA Kit (PacBio, Menlo Park, CA). PacBio HiFi library preparation and sequencing were performed at the UC Davis Genome Center. Libraries were sequenced on the PacBio Revio platform, with two samples multiplexed per SMRT Cell for most accessions, except for the ‘Golden Hills’ sample, which was sequenced on a single SMRT Cell without multiplexing, resulting in approximately twofold higher sequencing coverage compared with other samples. Hi-C library preparation and sequencing were performed by Novogene (Beijing, China) for six *Pistacia* species: *P. terebinthus, P. afghanistania, P. atlantica, P. chinensis, P. weinmannifolia, P. mexicana*. The statistics of Hi-C data for eight samples, including six species and UCB1 parents, *P. atlantica* and *P. integerrima* trees, is summarized in (Supplementary Table S8).

For the third sequencing batch for UCB1 parents, young leaves from *P*. *atlantica* (female) and *P*. *integerrima* (male) were harvested in the spring and summer from trees located at Foundation Plant Services, UC Davis, for the construction of PacBio HiFi and Oxford Nanopore Technology (ONT) long-read libraries. Leaves were collected in 50 mL Falcon tubes. The samples were then transported to the laboratory on ice packs. Prior to storage at −80°C, the samples were flash-frozen in liquid nitrogen. High molecular weight DNA for ONT sequencing was extracted using a CTAB protocol with the addition of 1% PVP-40,000 and 1% sodium metabisulfite to the extraction buffer. A Salt:Chloroform Wash was subsequently performed to remove polysaccharides and further purify the DNA prior to library preparation. Extracted DNA was stored at 4°C overnight, quantified using a Qubit fluorometer, and evaluated on a 0.5% agarose gel. DNA quantity and quality were further assessed by pulsed-field gel electrophoresis at the DNA Technologies Core at UC Davis. Oxford Nanopore libraries were prepared using an Oxford Nanopore Technologies library preparation kit SQK-LSK109, and the sample was sequenced on R9.4.1 flow cell. For *P. integerrima*, the sequencing run was set up using the MinKNOW version PromethION 19.06.9, and the data was basecalled with ont-guppy-for-minknow 3.0.5. For *P. atlantica* (Patl2), the sequencing run was set up using the MinKNOW version PromethION 19.05.1, and the data was basecalled with ont-guppy-for-minknow 3.0.3. The Qiagen DNeasy Plant Mini Kit (Qiagen, Hilden, Germany) was used for DNA extraction with minor modifications for HiFi library preparation. HiFi libraries were prepared using the standard Pacific Biosciences SMRTbell Express Template Prep Kit 2.0 protocol for whole-genome sequencing. High-molecular-weight DNA was sheared to a target size of approximately 15–20 kb, converted into SMRTbell libraries, size-selected, and sequenced on the PacBio Revio platform by the DNA Technologies Core.

### Genome assembly

A genome survey was performed to estimate genome size, repetitiveness, and heterozygosity for each accession. PacBio HiFi reads were used to count 21-mers with Jellyfish v2.2.10^55^. The resulting k-mer frequency histograms were analyzed using GenomeScope v1 (web implementation) to infer genome-wide characteristics^56^.

For *Pistacia vera* cultivars, *de novo* haplotype-resolved assemblies were generated for each sample using hifiasm v0.19.8^57^. To reduce potential misassemblies and apply a consistent minimum read-support threshold across datasets with varying sequencing depths, assemblies were run with an empirically selected ‘--b-cov’ parameter. Specifically, ‘--b-cov’ was set to 2 for accessions with approximately 40-fold HiFi coverage (six *P. vera* cultivars: ‘Kerman’, ‘Mateur’, ‘Sirora’, ‘Napoletana’, ‘Chaparrillo’, and ‘T41’), to 10 for accessions with approximately 75-fold coverage for ‘Gumdrop’, and to 20 for ‘Golden Hills’ (approximately 150-fold coverage). The resulting phased haplotype assemblies were used for subsequent scaffolding and chromosome-scale pseudomolecule construction.

For seven *Pistacia* wild species with generated Hi-C data, we performed *de novo* assembly using hifiasm v0.25.0 with integrated Hi-C phasing. Assemblies were run with the ‘--telo-m CCCTAAA’ parameter to enable detection of canonical plant telomeric repeats during graph resolution and chromosome-end inference. For three *Pistacia* species lacking Hi-C data (*P*. *palaestina*, *P*. *khinjuk*, and *P*. *lentiscus*), assemblies were generated using hifiasm v0.25.0 with the parameters ‘--b-cov 2 --dual-scaf --telo-m CCCTAAA’, enabling depth-filtered assembly, dual-scaffold graph, and telomeric motif detection. Additional *P*. *atlantica* haplotype genomes were reconstructed using MoGAAAP v0.2.3 pipeline^58^ with HiFi, Hi-C, and ONT reads. We then performed minor scaffolding corrections and ordered the chromosomes based on the previously published *P*. *atlantica* genome assembly^53^ as the reference.

### Scaffolding and chromosome construction

For the eight *Pistacia vera* cultivars, all sixteen haplotype assemblies were scaffolded to chromosome-scale using the high-quality ‘Kerman’ reference genome^20^. Reference-guided scaffolding was performed with RagTag v2.1.0^59^ using default parameters, producing chromosome-level pseudomolecules for each haplotype.

For seven *Pistacia* wild species with available Hi-C data, an initial Hi-C-based scaffolding strategy was applied. Hi-C reads were first mapped to the haplotype-resolved assemblies using BWA-MEM v0.7.19^60^. Scaffolding was then performed with YaHS v.1.2.2^6^^1^ to generate Hi-C-informed scaffold structures. To preserve contig integrity and prioritize sequence continuity derived from the HiFi-based hifiasm assemblies, the YaHS scaffolds were subsequently used as a reference guide in RagTag v2.1.0. This two-step strategy allowed chromosome-scale ordering and orientation while minimizing potential contig fragmentation or misjoins introduced by short-read Hi-C mapping, particularly in highly repetitive regions such as centromeres and megabase-scale satellite arrays.

For three *Pistacia* species lacking Hi-C data (*P. palaestina*, *P. khinjuk*, and *P. lentiscus*), a reference-guided scaffolding approach was applied based on phylogenetic proximity within the genus. For each species, the 15 chromosomes of primary assembly of the closest relative species were selected as the reference, and haplotype assemblies were scaffolded using RagTag v2.1.0 with default settings^59^.

We also corrected two chromosomes in the scaffolds by hand, ‘Sirora’ chromosome 12 and ‘T41’ chromosome 8. In both cases the terminal region, comprising a satellite array together with the adjacent non-repetitive arm sequence, appeared twice in one haplotype and was missing from the other, indicating that both allelic copies of the chromosome end had been placed in the same phase. We identified these cases from self-identity heatmaps, assembly breakpoints, and the presence and orientation of canonical telomeric repeats at scaffold ends, then moved one copy to the opposite haplotype and reoriented it to match.

The completeness of final assemblies, scaffolds, and 15 chromosomes was assessed using BUSCO (Benchmarking Universal Single-Copy Orthologs) v5.8.0^62^ with the eudicotyledons_odb12 database (Supplementary Table S3). We generated percent-identity heatmaps in 10 kb windows with ModDotPlot v0.9.9^63^ with static mode. Assembly gaps were counted as runs of N, and a chromosome end was scored as capped when a telomeric repeat (TTTAGGG)n occurred within its terminal 5 kb (Extended Data Fig. 1; Supplementary Table S4). Gap density (gaps per Mb) in array and non-array regions was compared across haplotypes with a paired Wilcoxon signed-rank test (Extended Data Fig. 2; Supplementary Table S5).

### Tandem repeat annotation and refinement

Genome-wide tandem repeat annotation was performed using Tandem Repeat Annotation and Structural Hierarchy (TRASH)^64^, which identifies tandemly repeated sequences based on periodic k-mer signatures. TRASH was run with the parameters ‘--minhor 1000’ and ‘--maxdiv 0’ to suppress higher-order repeat (HOR) formation and to retain individual repeat monomers within large satellite arrays. This configuration was chosen to capture all constituent monomers within tandem arrays, particularly satellite array-associated repeats that predominantly consist of ∼178 bp units. The genomic distribution of major repeat families was first inspected using Circos plots generated by TRASH. Based on repeat density, array length, and monomer contiguity, array regions were delineated for each chromosome across all 16 haplotype assemblies.

For downstream analyses, repeat monomers located within the defined satellite array regions were extracted from the TRASH output and filtered to retain sequences between 176 and 180 bp in length. To normalize monomer orientation and coordinate sequence frames, we examined sequence conservation at the 5′ end of each monomer. The majority of satellite repeat monomers shared a highly conserved 10 bp motif at the 5′ end. Using the consensus sequence “TAGGGCCTAT” as a reference, each monomer sequence was circularly rotated to place this motif at the 5′ terminus, allowing up to three mismatches to accommodate natural sequence variation. This rotation step was implemented using a custom Python script.

To validate monomer orientation consistency and to detect residual inversions, all monomers within each chromosome were aligned using MAFFT v7.525^65^ with the parameters ‘--adjustdirection --retree 1 --maxiterate 0’, which allows automatic sequence reversal to optimize alignment. In most cases, incorrectly oriented monomers were successfully corrected during alignment. However, in some instances, the presence of a small number of reversed monomers at the top of the input FASTA file caused MAFFT to invert the majority of correctly oriented sequences. In such cases, affected monomers were manually reoriented, and MAFFT alignment was rerun to restore a consistent sequence frame. Final monomer orientation and frame consistency were verified based on the polished multiple sequence alignments, yielding high-confidence, uniformly oriented satellite repeat monomer sets for each chromosome and haplotype.

To compare the proportion of 176 to 180 bp tandem repeat between raw HiFi reads and the corresponding haplotype assemblies, we ran TRF-mod (https://github.com/lh3/TRF-mod), a build of Tandem Repeat Finder (TRF) that preserves the original algorithm while adding a BED output format and a flag-based interface^66^. We used the standard TRF scoring parameters and set the maximum array size to 10 Mb and the maximum period size to 180 bp rather than the default 500 bp so that higher-order repeats built from the ∼178 bp monomer were not reported as single long-period units. From the raw BED output we retained intervals with a period size between 176 and 180 bp, then merged overlapping intervals with bedtools merge, because TRF reports the same array at several period sizes.

### Terminal satellite array annotation

Plotting the resulting monomer distributions along each chromosome from TRASH showed tandem repeat concentrated at chromosome termini, which gave us the putative terminal arrays that the following procedure was designed to delimit. We then defined array boundaries in six steps. First, we pooled the per-haplotype TRASH monomer tables and retained monomers longer than 170 bp and shorter than 190 bp, the size window containing the ∼178 bp array monomer. Second, we ordered the retained monomers along each chromosome and chained them into candidate blocks, starting a new block wherever the distance from the end of the previous monomer to the start of the next exceeded 500 kb. This distance was chosen to keep an array intact across internal interruptions such as transposable element insertions, rather than splitting it into fragments. Third, we summarized each block by the start coordinate of its first monomer, the end coordinate of its last monomer, the number of monomers it contains, and its span, and we discarded blocks of fewer than 10 monomers as isolated tandem repeat rather than array. Fourth, we classified each remaining block by its position on the chromosome. We took chromosome lengths from the assembly FASTA index and measured, for each block, the distance from the chromosome start to the block’s first monomer and the distance from the block’s last monomer to the chromosome end. A block beginning within 10% of the chromosome length of coordinate zero was labelled start, a block finishing within 10% of the chromosome length of the chromosome end was labelled end, and all others were labelled interstitial. Fifth, we inspected the candidate boundaries manually against the TRASH monomer distributions for each chromosome, and adjusted them where the automated chaining had merged two adjacent arrays or divided a single array across an internal interruption. Finally, we retained the blocks labelled start or end and, among these, kept those containing at least 500 monomers. Monomer strand was taken from the TRASH output, and telomere-like repeats were taken from the same output as 7 to 8 bp repeat units; those inside array boundaries were classed as ITSs and those outside arrays at chromosome ends as terminal telomeres (Figs. 1e,f and 3e; Extended Data Fig. 11). The relationship between array size and chromosome length was tested for each array-bearing chromosome by ordinary least-squares regression across the 16 *P. vera* haplotypes (Extended Data Fig. 9).

### K-mer analysis

For an initial k-mer-based comparison, we built canonical 31-mer indexes with PanKmer v0.20.4^67^ and converted each resulting adjacency matrix of shared k-mer counts to k-mer based ANI computed with PanKmer. We ran both analyses separately on three sequence sets, whole genomes, the 368 array-bearing chromosomes, and the 368 array-only sequences, then rendered the ANI matrices as heatmaps with custom R scripts.

### Nucleotide diversity and consensus sequence

Using the final aligned, refinement-filtered monomer sets, we first calculated the count of each nucleotide at each aligned base position for every array-bearing chromosome and haplotype. The per-base nucleotide frequencies gave two outputs: a consensus sequence, assigned as the most frequent base at each position, and nucleotide diversity, calculated with the uncorrected estimator π = 1 – Σpᵢ² (pᵢ = frequency of nucleotide i among aligned monomers at that position).

### Monomer substitution spectra

We inferred derived single-base substitutions among monomers of each array from its per-array alignment. For each alignment column, we grouped the unique monomer sequences that differ by only one nucleotide; defining candidate substitutions. Ancestral state was taken as the array level consensus (most frequent non-gap base at that position). Each substitution was assigned its trinucleotide context from the flanking bases of the ancestral sequence (pairs with terminal or gap-adjacent focal positions were excluded), folded onto the pyrimidine (C/T) reference strand following the standard 96-context convention. Spectra were normalized by the background trinucleotide frequencies of the array, estimated from 1,000 randomly sampled gap-stripped monomers (Fig. 2d).

### Stepwise mutation chains

To examine whether monomer variants form stepwise mutational series, we built a directed mutation network for each array. Nodes are unique monomer sequences, edges connect an ancestral (consensus-bearing) sequence to a derived sequence differing at a single aligned position, using the substitution calls described above and retaining derived sequences with a unique ancestral assignment. We then kept connected components that are chain-like with at least 10 nodes with at least half of nodes having degree ≤ 2 and drew the network with a stress layout (tidygraph/ggraph in R) (Fig. 2c). For identical-monomer pairs, we grouped monomers of identical sequence within each array and recorded, for every pair, the distance in repeat units (difference in monomer index) and whether the two lay on the same or opposite strands (Fig. 2f; Extended Data Fig. 8); for the super-pangenome comparison (Fig. 5d), arrays with fewer than 100 identical pairs were excluded. Divergence from consensus was the Levenshtein distance between each refined monomer (gaps removed) and its array consensus, tallied by chromosome (Fig. 5b). To locate recent local expansion between the ‘Sirora’ hap1 and ‘Gumdrop’ hap2 Chr15 arrays, we counted each distinct monomer sequence in both arrays and mapped monomers whose counts differed back to their array positions (Fig. 5a).

### Simulation

#### Forward simulation of terminal satellite array evolution

We simulated satellite array evolution with reCYCLing, a forward-time simulator written for this study (R package v1.9.2; https://github.com/monroe-lab/reCYCLing). A simulated genome is a set of chromosomes, each carrying one array that starts as identical copies of a single 178 bp ancestral monomer. In each generation, arrays change by local (tandem) duplication, long-range duplication within a chromosome, duplicative exchange of blocks between chromosomes, hotspot feedback (duplication concentrated on monomer families that are already abundant), single-monomer gene conversion, deletion and point substitution. The model therefore describes arrays turning over in place rather than growing from a single founder repeat. The full model specification is given in the package documentation (MODEL.md), and all parameters and priors are listed in the simulation code repository (see Software and code availability).

Some settings are fixed rather than estimated. The substitution rate is fixed at 5 × 10⁻⁵ per bp per generation and defines the model’s time unit (one clock step), so fitted ages are in molecular-clock units rather than years. Long-range duplications and exchanged blocks are inserted in reverse orientation with fixed probabilities. Gene conversion copies one monomer at a time, because a variable tract length could not be distinguished from the size of exchanged blocks. Deletion is not estimated. Its rate is set each generation to balance the expected gain from local and long-range duplication, with an extra correction when total array size drifts more than 10% from its target, which keeps simulated arrays from expanding without limit or disappearing.

#### Summary statistics

Each real or simulated genome is reduced to 89 summary statistics describing how identical monomers are distributed within and between chromosomes (all 89 are defined in the simulation code repository). We used 74 of them for inference: the distribution of distances between identical monomers on the same chromosome (20 log-spaced bins), divergence from the array consensus, the size distribution of families of identical monomers, how often monomers recur within and between chromosomes, total array size, two hotspot statistics and 18 statistics describing how sequence is shared between chromosomes. Divergence statistics use monomers within 22 substitutions of the array consensus, which excludes ancient outlier monomers. Pairs of identical monomers are subsampled above fixed caps, in the same way for real and simulated genomes.

#### Reference table and ABC random-forest inference

We drew 45,000 parameter sets from the prior and simulated one genome for each on the UC Davis Farm cluster (44,998 completed). In these simulations, the number of array-bearing chromosomes and their starting array sizes were also drawn from the prior. We discarded 2,087 simulations (4.6%) with more than 5 × 10⁷ pairs of identical monomers, which are far outside the observed range and slow to score, 35 with no scorable array and 125 with a missing value for at least one statistic, leaving 42,751 simulations for training. The pair cap removed mostly very young genomes (40% of draws younger than 300 clock steps, at most 0.2% of older draws), well below the fitted age of ‘Kerman’ hap2 (912 to 1,258 steps, 95% credible interval). Long-range duplication, between-chromosome exchange, hotspot feedback and gene conversion each had a one-third prior probability of being absent. We used ABC random forests for model choice^68^ and parameter estimation^69^ (abcrf v2.0, 500 trees per forest), fitting the ‘Kerman’ hap2 arrays and estimating each mechanism’s parameters only from simulations in which that mechanism was present.

#### Real-time calibration

Because one clock step is defined by the substitution rate, fitted rates are relative to the satellite’s own mutational clock. To convert them to years, we anchored the fitted array age to approximately 20 Myr, an age between the crown (15.68 Ma)^33^ and stem (∼37.6 Ma)^34^ ages of *Pistacia*, so that years per clock step equal 20 Myr divided by the fitted age; ranges in years span the crown and stem ages. We did not use a published substitution rate instead, because even the rate measured in a fast-growing tropical tree (8.05 × 10⁻¹⁰ per bp per year)^70^, with oak slower still^71^, would make the arrays older than the *Pistacia* stem. The 20 Myr anchor instead implies a satellite substitution rate of ≈2.7 × 10⁻⁹ per bp per year, more than threefold faster than that tree rate, consistent with concerted evolution adding turnover beyond point mutation. One clock step corresponds to ≈18,500 years (several hundred pistachio generations), so the fitted rates describe structural changes *retained* along the ‘Kerman’ hap2 lineage, not rates of new events per meiosis.

#### Software and code availability

Analyses used R 4.5.1 and R 4.4.2 (Farm cluster), reCYCLing v1.9.0 to v1.9.2 (identical simulator code), abcrf v2.0 with ranger v0.18.0^72^ and data.table v1.18.2.1. Simulation and inference code, frozen inputs that reproduce Fig. 5e, and tables of all model parameters and summary statistics are available at https://github.com/monroe-lab/Pistacia_satellite_simulation. The reCYCLing simulator is available at https://github.com/monroe-lab/reCYCLing.

### Identification and validation of shared satellite array blocks

To identify shared sequence blocks among satellite arrays, shared blocks were detected using a seed-and-chain approach, starting with three consecutive identical monomers in either forward or reverse order, excluding seeds above the 99.9th percentile of frequency. Seeds were chained with a maximum diagonal deviation of five monomers and a maximum gap of ten monomers, then extended until the alignment score (+3 for an identical pair, +1 for a close pair (5 bp or fewer divergence), −1 for a far pair) dropped six points below its maximum. Aligned monomer pairs were classified as identical, closely related (edit distance ≤5 bp) or divergent (>5 bp). Significance was assessed using ten replicates with monomer order shuffled within gap-free array segments. Blocks were retained at a false discovery rate ≤1%, with an alignment score ≥10 and at least five aligned monomers.

Blocks were classified by the genomic relationships between copies: bHAP (between haplotypes of the same accession), bACC (between accessions (cultivars) of the same species), bSP (between species), bCHRin (between chromosomes within a haplotype), bCHRhap (between chromosomes in different haplotypes of the same accession) and bCHRout (between chromosomes of different accessions). To identify multi-array shared stretches, bSP, bCHRin, bCHRhap and bCHRout blocks with ≥20 aligned monomers were used as seeds. Additional arrays were included when their blocks covered ≥50% of the seed interval in either original array. Candidates shared by at least two species (counting all *P. vera* cultivars as one species) were merged when they shared a carrier interval overlapping by ≥50% of the shorter interval, yielding 235 shared stretches.

To validate these regions, PacBio HiFi reads were mapped to the combined haplotype assemblies of each accession using minimap2 v2.24-r1122^73^ (-ax map-hifi --secondary=no -p 0.95 --end-bonus=5 --eqx). Mapped primary alignments, including those with mapping quality zero, were retained using samtools^74^ (view -F 256 -F 2048 -F 4) to account for highly similar sequences between haplotypes. A region was considered supported when ≥3 reads spanned each boundary with ≥5 kb aligned on both sides. For genome-wide coverage (Extended Data Fig. 4), mean HiFi depth was computed in 60 equal bins per chromosome after scaling each accession to a common median depth. For *P*. *integerrima* and *P*. *vera* ‘Gumdrop’ (Extended Data Figs. 5 and 6), HiFi and ONT read depth was divided by the genome-wide median outside arrays, and a junction or ITS cluster was counted as spanned by reads aligned at least 5 kb on each side.

### Transposable element annotation

Transposable elements (TEs) were identified using the Extensive De Novo TE Annotator (EDTA) v2.1.0 pipeline^75^. An initial *de novo* TE library was generated for each assembly and subsequently curated to reduce false positives derived from protein-coding genes. Specifically, sequences in the nonredundant TE library that showed significant similarity to plant proteins were removed using PROTEXCLUDER v1.2 (https://www.canr.msu.edu/hrt/uploads/535/78637/ProtExcluder1.2.tar.gz). The curated TE library produced by PROTEXCLUDER was then used as input for a final round of TE annotation with EDTA, yielding refined transposable element annotations for each haplotype.

### Phylogenetic analysis

We inferred genome-wide phylogenetic relationships among the 38 haplotype-resolved *Pistacia* assemblies using conserved single-copy BUSCO loci. We ran BUSCO v5.8.0^62,76^ independently for each assembly with the eudicotyledons_odb12 database, and 2,078 single-copy BUSCO genes shared across all haplotypes were retained. Each locus was aligned across the 38 haplotypes using MAFFT v7.525^65^, and poorly aligned regions were removed with trimAl v1.5.rev0^77^. Trimmed alignments were concatenated into a genome-wide supermatrix using AMAS^78^, with a partition file generated to preserve gene-level partitioning. Maximum-likelihood phylogenetic inference was performed with IQ-TREE v2.4.0^79^ using ModelFinder with partition merging enabled (MFP+MERGE) to identify the best-fitting substitution models and partitioning scheme. Branch support was assessed with 1,000 ultrafast bootstrap replicates.

### Genome synteny

We inferred synteny across all 38 haplotype assemblies with DEEPSPACE v0.1 (https://github.com/jtlovell/DEEPSPACE), which applies the GENESPACE^80^ synteny-calling method to windowed whole-genome alignments rather than to peptide alignments, so no annotation is required. We then read the synteny-constrained windowed hits (*.syn.paf.gz) into custom R script and drew ribbons with the satellite arrays overlaid.

### CpG methylation calling

To examine the distribution of CpG methylation across the *P*. *vera* ‘Golden Hills’ genome, we called 5mC from PacBio HiFi reads generated on the Revio platform, which carries per-read methylation calls. We aligned the HiFi reads to each *P. vera* Golden Hills haplotype assembly separately with pbmm2 v1.17.0 included in PacBio tool kit pbtk v3.5.0 (https://github.com/pacificbiosciences/pbtk), then sorted and indexed the alignments with samtools v1.22.1^74^. We called per-site CpG methylation with ‘aligned_bam_to_cpg_scores’ from pb-CpG-tools v3.0.0 in model pileup mode. The primary track reported, per window, the percentage of analyzed CpG sites whose model methylation score reaches 80 or above.

### Gene annotation

To add gene distribution to comparative analysis of CENH3-enriched regions alongside transposable elements, tandem repeats, and CpG methylation, we annotated gene models structurally on the *P*. *vera* Golden Hills haplotypes using Helixer v0.3.6^81^ with the pretrained land_plant lineage model ‘land_plant_v0.3_a_0100.h5’. We used the resulting gene coordinates to compute gene density in 500 kb windows.

### Identification of *Pistacia* CENH3

We identified the CENH3 of *Pistacia vera* ‘Kerman’ based on the Pfam domain from the functional annotation. We also identified the canonical histone H3 of *P*. *vera* ‘Kerman’ using BLASTP v2.16.0^82^ with the CENH3 protein sequence as a query and the protein sequences of all annotated genes as the reference. We validated these CENH3 and histone H3 sequences by aligning them with the *Arabidopsis thaliana* CENH3 protein HTR12 (AT1G01370) and histone H3.3 (AT4G40030) sequences using MAFFT v7.525^65^. The alignment confirmed a conserved protein sequence of CENH3 and histone H3. We then identified CENH3 proteins in *P*. *vera* ‘Golden Hills’ and the other *Pistacia* species using BLASTP and validated their sequence conservation based on the alignment.

### Anti-CENH3 antibody generation

From the *Pistacia* CENH3 protein sequence, the peptide RNRRQSGAKVTSPAC was selected based on strong antigenicity, high hydrophilicity, and low homology with canonical histone H3, and was used for immunization. Antibody production was carried out by GenScript (Piscataway, NJ, USA). The peptide was chemically synthesized, conjugated to keyhole limpet hemocyanin (KLH), and used to immunize two New Zealand white rabbits. The antibody response of each animal was monitored separately by indirect ELISA against the free peptide (4 µg/ml coating, 100 µl per well), and after the third immunization both rabbits had reached a titer of 1:512,000. Because the two animals responded equivalently, their antisera were collected after the final boost and pooled, and the antibody was purified from the pooled serum by antigen affinity chromatography against the immunizing peptide. The resulting single lot of purified anti-CENH3 antibody had a titer greater than 1:512,000 by indirect ELISA, whereas an isotype rabbit IgG control tested in parallel gave a titer below 1:1,000. The antibody was supplied at 1.270 mg/ml in phosphate-buffered saline (pH 7.2) with 0.02% ProClin 300, and was aliquoted and stored at -20 °C until use.

### CENH3 CUT&RUN experiment

Nuclei were isolated following a protocol adapted from^83^. Approximately 500 mg of fresh leaf tissue from shoot cultures of *P. vera* cultivar ‘Golden Hills’ was ground into a fine powder in liquid nitrogen and incubated in 5 ml of nuclei isolation buffer (0.25 M sucrose, 10 mM Tris-HCl pH 8.0, 10 mM MgCl_2_, 1% Triton X-100, 0.1% β-mercaptoethanol, 0.5 mM spermidine, 1X cOmplete™ EDTA-free Protease Inhibitor Cocktail) on ice for 20 min. The lysate was sequentially filtered through 70 μm and 40 μm cell strainers and centrifuged at 3000 × g for 15 min at 4°C to form a pellet. The supernatant was discarded and the pellet resuspended in 5 ml of nuclei isolation buffer using a wide-bore tip. The lysate was centrifuged again under the same conditions. The supernatant was discarded, and the final nuclear pellet was resuspended in 1 ml of nuclei storage buffer (0.25 M sucrose, 10 mM Tris-HCl pH 8.0, 10 mM MgCl_2_, 0.5 mM spermidine, 1X protease inhibitor cocktail, 30% glycerol) for subsequent steps.

We performed CUT&RUN using the EpiCypher CUTANA™ ChIC/CUT&RUN Kit (14-1048), following the manufacturer’s protocol (v6.1) with modifications. For each reaction, 100,000 isolated nuclei were immobilized on activated Concanavalin A (ConA) beads provided in the kit. Bead-bound nuclei were incubated overnight at 4 °C on a nutator at 15 rpm in 50 μl of antibody buffer (1X protease inhibitor, 0.5 mM spermidine, 0.01% (w/v) digitonin, 2 mM EDTA in pre-wash buffer) containing rabbit anti-CENH3 antibody raised against *Pistacia* CENH3. Negative control reactions were incubated in parallel with rabbit IgG (EpiCypher 13-0042).

Following primary antibody incubation, samples were washed and resuspended in cell permeabilization buffer (1X protease inhibitor, 0.5 mM spermidine, 0.01% (w/v) digitonin in pre-wash buffer) containing 2.5 μl pAG-MNase for 10 min at room temperature. Chromatin digestion was activated by adding 100 mM CaCl2 and incubating at 4 °C for 2 h. Digestion was stopped with stop buffer, and released chromatin fragments were purified using CUTANA DNA Purification Beads (1.8X bead-to-sample ratio) and eluted in 0.1X TE Buffer, following the kit’s standard bead cleanup protocol.

Sequencing libraries were prepared using the EpiCypher CUTANA™ CUT&RUN Library Prep Kit (14-1001), with 14 cycles of PCR amplification. Libraries were sequenced as 150 bp paired-end reads on the Element Bio AVITI platform at UC Davis Genome Center.

### CENH3 CUT&RUN data analysis

We processed raw CENH3 CUT&RUN reads with fastp (v0.23.4)^84^ to remove adapters and low-quality bases (minimum length 20 bp), with paired-end adapter autodetection. The two haplotype Golden Hills assemblies were concatenated into a single reference with haplotype-prefixed contig names, and cleaned reads were aligned with Bowtie2 (v2.5.3)^85^ in end-to-end, very-sensitive mode retaining properly paired alignments (--no-mixed --no-discordant --dovetail --minins 10 --maxins 700). No mapping-quality filter was applied, so multimapping reads within satellite arrays were retained. Because each library carried a unique molecular identifier (UMI), duplicates were removed by both mapping position and UMI and duplicates marked with samtools markdup --barcode-tag. Deduplicated alignments from both CENH3 replicates were pooled for peak calling.

Coverage tracks were generated with deepTools2 (v3.5.5)^86^ bamCoverage (--normalizeUsing CPM), and log₂(CENH3/IgG) enrichment was computed with bamCompare using the “--normalizeUsing CPM --scaleFactorsMethod None” option, with IgG as the control. CENH3-enriched domains were identified with MACS3 (v3.0.1)^87^ using “--broad --min-length 5000 --keep-dup all” against the IgG control. To define one core domain per chromosome, confident broad peaks (fold-enrichment ≥ 2, q ≤ 0.1) were merged when within 400 kb of one another and intervals shorter than 20 kb were discarded. As an independent measure of mappability, the fraction of uniquely mapping reads (MAPQ ≥ 30) was computed per bin. Finally, centromere domains were integrated with CpG methylation, tandem repeat (TRs), transposable elements (TEs), and gene annotations for figure generation, and their positions were compared with satellite arrays to distinguish centromeric from terminal satellite array regions. CENH3 domains defined in ‘Golden Hills’ were transferred to the ‘Kerman’ haplotypes as the corresponding positions in minimap2 whole-genome alignments (Fig. 1e).

## Acknowledgments

Research was supported by the California Pistachio Research Board (UC Davis award nos. A21-3457-001, A22-3230-001, A23-3491-001, A24-3549-001, A25-3353-001, and A26-3441-001 to J.G.M.) and by the USDA National Institute of Food and Agriculture, Specialty Crop Research Initiative (award no. 2022-51181-38327; PI P.J. Brown, Co-PI J.G.M.). Support for sequencing was also provided by a Pacific Biosciences SMRT Grant. We thank Luigi Cattivelli and Paolo Bagnaresi for their valuable contribution to the preparation of the PacBio SMRT Grant application. We acknowledge the UC Davis High-Performance Computing (HPC) Core Facility (Farm cluster) for providing computational resources used for most computationally intensive analyses in this study, and the UC Davis Genome Center for sequencing.

## Data availability

The raw sequencing data and the *Pistacia* genomes generated in this study will be made available at NCBI BioProject PRJNA1558017 at time of manuscript acceptance. The raw sequencing data and the genomes for UCB1 parents, *P. atlantica* and *P. integerrima*, will be made available at NCBI BioProjects PRJNA661055 and PRJNA661052, respectively. The *Pistacia* genomes will also be available at the Pistachiomics database managed by the Monroe Lab at UC Davis (https://pistachiomics.sf.ucdavis.edu/).

## Code availability

Code associated with data analysis is available at the GitHub page (https://github.com/monroe-lab/Pistacia_satellite_array_evolution). Inquiries about the code and software usage can be directed to Chaehee Lee and J. Grey Monroe.

## Author contributions

**Author list:** Chaehee Lee (**C.L.**), Pablo Carbonell-Bejerano (**P.C.-B.**), Matthew W. Davis (**M.W.D.**), Satoyo Oya (**S.O.**), Vianney Ahn (**V.A.**), Nattana Thongsima (**N.T.**), Kuntal Kumar Dey (**K.K.D.**), Franklin Lewis (**F.L.**), Adela Mena-Morales (**A.M.-M.**), Annalisa Marchese (**A.M.**), Antonio Giovino (**A.G.**), Esaú Martínez Burgos (**E.M.B.**), Francesco Paolo Marra (**F.P.M.**), Lourdes Marchante Cuevas (**L.M.C.**), Luca Comai (**L.C.**), Richard Michelmore (**R.M.**), Patrick J. Brown (**P.J.B.**), J. Grey Monroe (**J.G.M.**). C.L. and J.G.M. conceived and designed the study. C.L., P.C.-B. and M.W.D. contributed to genome assembly. K.K.D. and R.M. provided genomic resources. C.L., M.W.D., F.L., A.M.-M., A.M., A.G., E.M.B., F.P.M. and L.M.C. contributed to plant material collection and preparation. C.L., V.A. and N.T. performed CUT&RUN experiments under the supervision of L.C. C.L. and J.G.M. performed the data analyses. C.L., M.W.D., S.O. and J.G.M. contributed to data visualization. C.L. and J.G.M. coordinated and supervised the research, with additional supervision from P.J.B., R.M. and L.C. J.G.M. and P.J.B. acquired funding. C.L., S.O. and J.G.M. wrote the manuscript with input from all authors.

## Ethics declarations

The authors declare no competing interests.

## Extended Data

Extended Data Fig. 1. Assembly gaps and telomere completeness across 38 *Pistacia* haplotype assemblies.

Extended Data Fig. 2. Assembly gap density in satellite-array and non-array regions across 38 *Pistacia* haplotypes.

Extended Data Fig. 3. Satellite array content (176-180 bp monomers) in PacBio HiFi reads versus the combined hap1 and hap2 assemblies of 19 *Pistacia* accessions.

Extended data Fig. 4. Genome-wide HiFi read-mapping coverage across 38 haplotypes. Rows are the hap1 and hap2 assemblies of 19 accessions.

Extended Data Fig. 5. HiFi and ONT read support across all *P. integerrima* arrays and the orientation junctions of the hap1 Chr05 array.

Extended Data Fig. 6. HiFi and ONT read support across all *P. vera* ‘Gumdrop’ arrays and the orientation junctions of the hap2 Chr04 array.

Extended Data Fig. 7. Genome-wide circos plot of both haplotypes of *P*. *vera* ‘Golden Hills’.

Extended Data Fig. 8. Short-range distance distribution between identical satellite monomers in *P. vera* ‘Kerman’ hap2 Chr07.

Extended Data Fig. 9. Satellite array size is a primary driver of chromosome length variation in the *P. vera* pan-genome.

Extended Data Fig. 10. Whole-genome k-mer analysis among all 38 *Pistacia* haplotype assemblies.

Extended Data Fig. 11. Super-pangenomic chromosome-scale visualization of structural dynamics within arrays.

Extended Data Fig. 12. K-mer-based sequence similarity among 368 satellite arrays across the *Pistacia* super-pangenome.

Extended Data Fig. 13. Detection and classification of copied stretches between satellite arrays.

Extended Data Fig. 14. Two blocks of stretch MS001 shared between chromosomes of different *Pistacia* species.

Extended Data Fig. 15. K-mer similarity of whole chromosomes and satellite arrays across four chromosome comparison classes.

Extended Data Fig. 16. Genome-wide distribution of the ∼178-bp satellite monomers across 38 *Pistacia* haplotypes.

Extended Data Fig. 17. Consensus satellite monomer for each of 368 arrays across 38 *Pistacia* haplotypes.

Extended Data Fig. 18. Per-position nucleotide diversity of the satellite monomer for every array-bearing haplotype and chromosome across 38 *Pistacia* haplotypes.

## Supplementary information

### Supplementary tables

Supplementary Table. S1 - Summary statistics of PacBio HiFi sequencing data

Supplementary Table. S2 - Summary statistics of 15 chromosomes of 38 haplotypes of the *Pistacia*

super-pangenome

Supplementary Table. S3 - The BUSCO (Benchmarking Universal Single-Copy Orthologs) assessment of 15 chromosomes of 38 haplotypes of *Pistacia* super-pangenome

Supplementary Table. S4 - Assembly gap counts and telomere capping completeness across all 38 haplotypes of the *Pistacia* super-pangenome

Supplementary Table. S5 - Statistical tests for differential gap density between satellite array and non-array regions

Supplementary Table. S6 - Comparison of ∼178 bp satellite repeat content between PacBio HiFi reads and the assembled haplotype genomes

Supplementary Table. S7 - Terminal satellite array size proportion in each chromosome across 16 haplotypes

Supplementary Table. S8 - Summary statistics of Hi-C sequencing data for eight *Pistacia* samples

