## Supplementary figures for "Massive satellite arrays drive 20 million years of chromosome-end restructuring across the *Pistacia* super-pangenome"

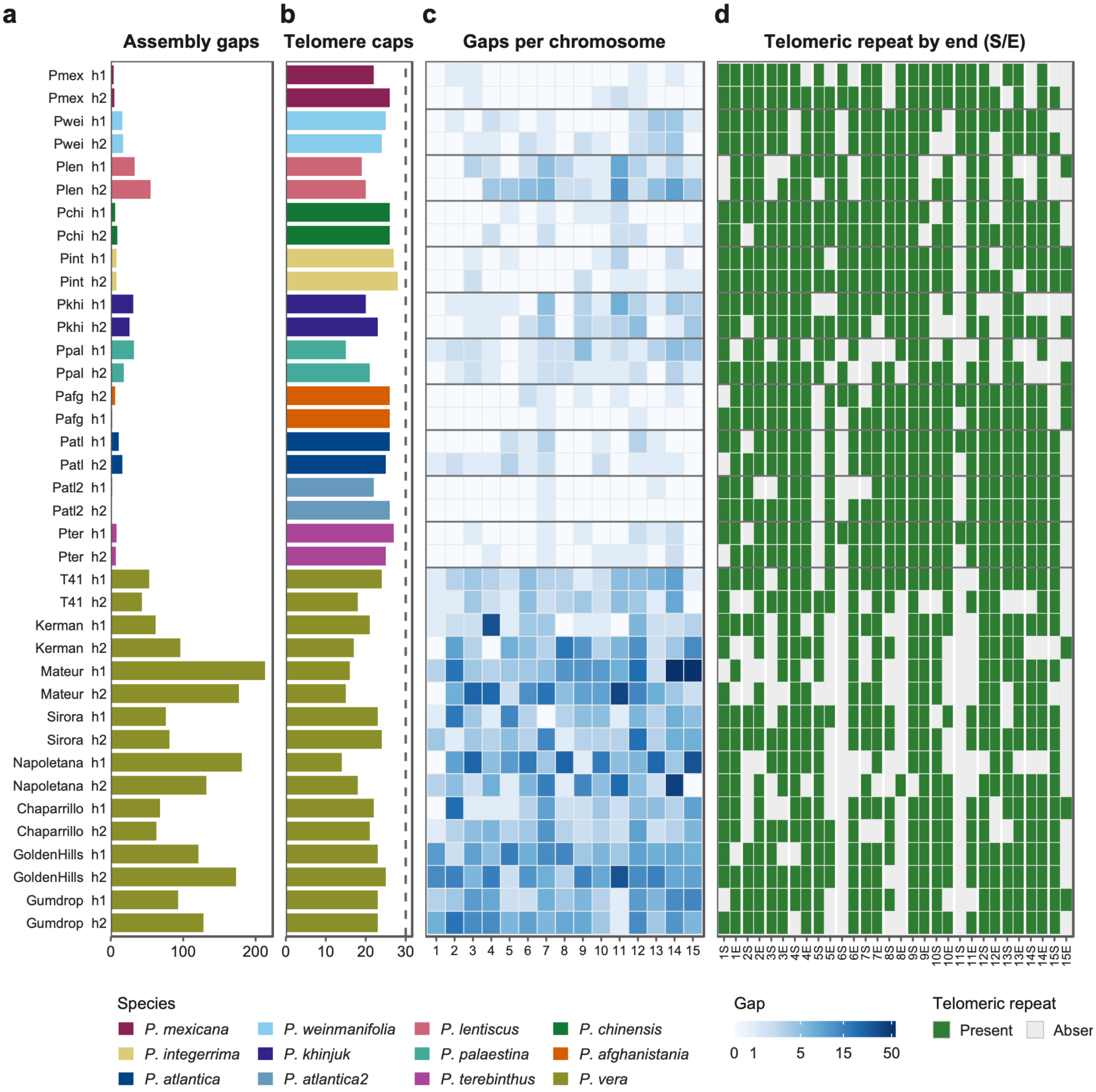


**Extended Data Fig. 1. Assembly gaps and telomere completeness across 38 *Pistacia* haplotype assemblies.** All panels share a vertical axis for all 38 haplotypes (11 *Pistacia* species, including eight *P. vera* cultivars; two haplotypes per accession), grouped and colored by species. **a,** Total assembly gaps per haplotype. **b,** Chromosome ends carrying a telomeric repeat (TTTAGGG)n within the terminal 5 kb, of 30; dashed line = fully capped. **c,** Gap count per chromosome (1–15) per haplotype (pseudo-log color scale). **d,** Telomeric-repeat presence (green) or absence (grey) at each chromosome end (1S–15E; S/E = start/end).

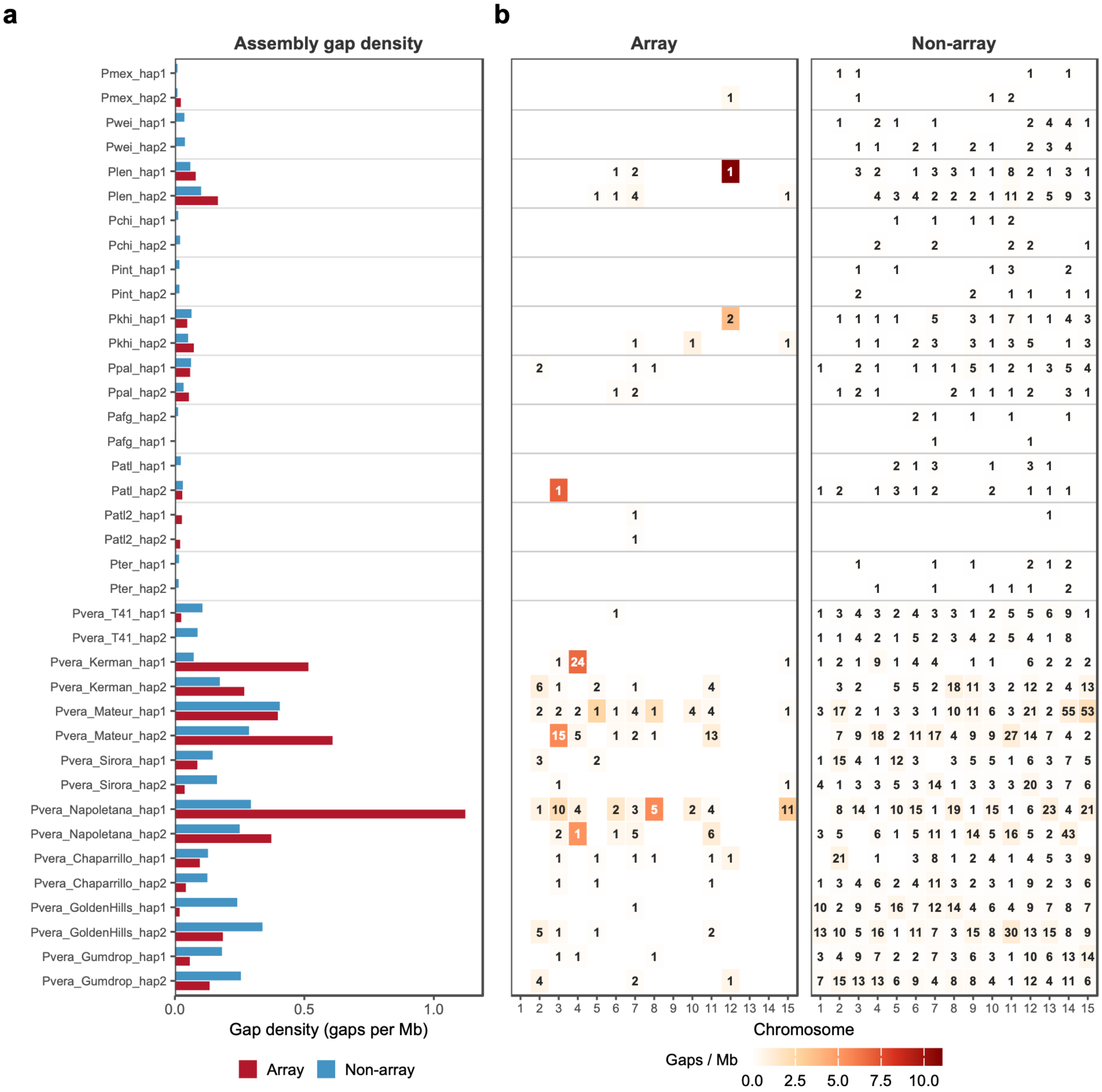


**Extended Data Fig. 2. Assembly gap density in satellite-array and non-array regions across 38 *Pistacia* haplotypes.** Panels **a** and **b** share one vertical axis for all 38 haplotypes (11 *Pistacia* species, including eight *P. vera* cultivars; faint rules separate species blocks). Array regions are the tandem-repeat (~178-bp monomer) arrays; non-array is the rest of the chromosome. **a,** Gap density (gaps per Mb of region) per haplotype as paired bars for array (red) and non-array (blue) regions. Array and non-array density did not differ across the 38 haplotypes (paired Wilcoxon, $p = 0.24$). **b,** Per-chromosome gap density (gaps/Mb) for array (left) and non-array (right) regions. Color is a shared white-to-dark-red scale (0 to 11.06 gaps/Mb); numerals give the raw gap count per cell (blank if zero). Overall, 220 of 2,081 gaps (10.6%) lie in array regions.

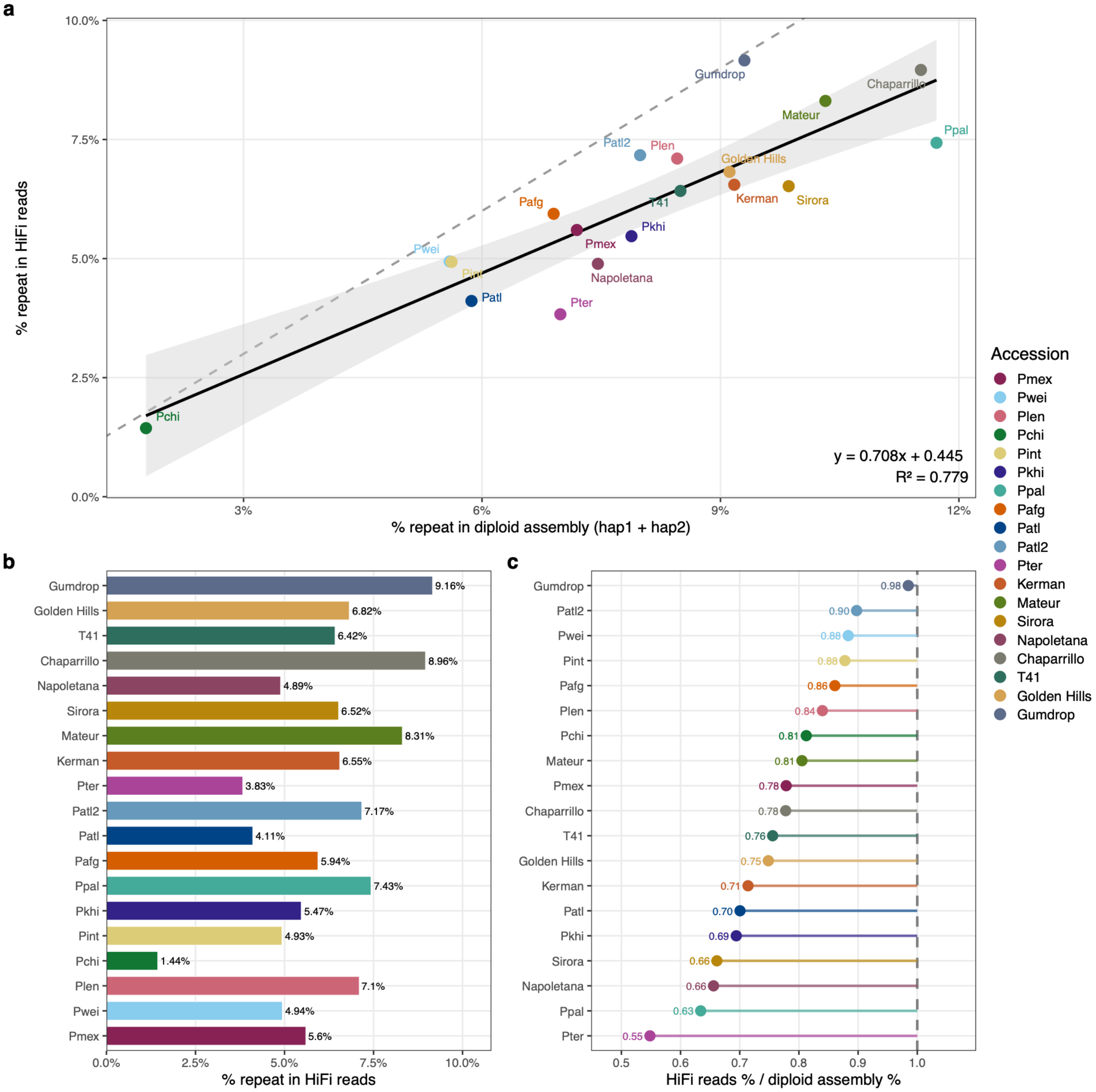


**Extended Data Fig. 3. Satellite array content (176-180 bp monomers) in PacBio HiFi reads versus the combined hap1 and hap2 assemblies of 19 *Pistacia* accessions.** We measured satellite array content with Tandem Repeats Finder. Assembly values combine both haplotypes (hap1 + hap2 array bp) / (hap1 + hap2 assembly size), because HiFi reads originate from both haplotypes. Colors denote accession. **a,** Combined assembly percentage versus HiFi read percentage per accession (n = 19); dashed line, 1:1; black line, linear regression ± 95% CI ($y = 0.708x + 0.445$, $R^2 = 0.779$). **b,** HiFi read percentage per accession. **c,** Ratio of HiFi reads to combined assembly percentage per accession; dashed line, ratio = 1.

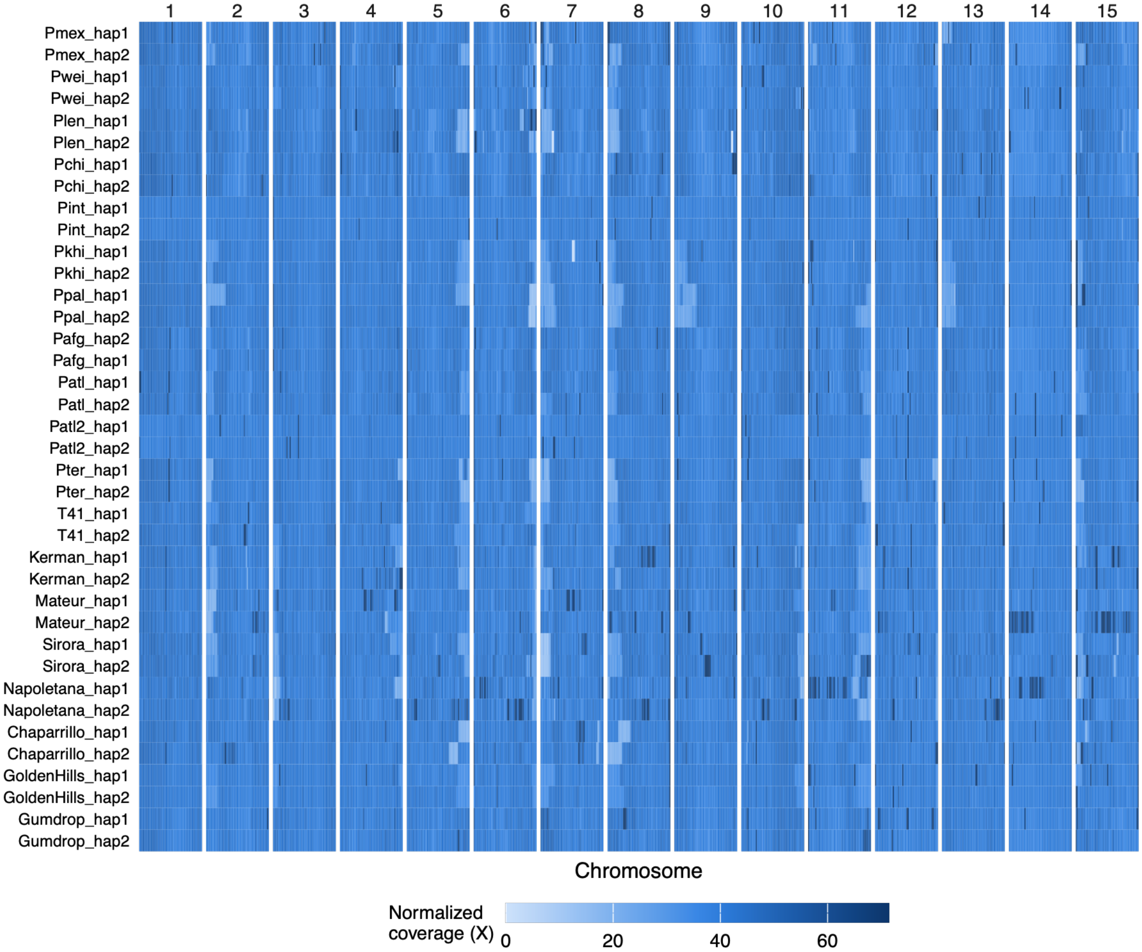


**Extended data Fig. 4. Genome-wide HiFi read-mapping coverage across 38 haplotypes. Rows are the hap1 and hap2 assemblies of 19 accessions.** Columns are the 15 chromosomes, each split into 60 equal bins. Color shows mean read coverage per bin after scaling every accession to a common median depth (42.1X). Bins above the 99th percentile (71.3X) take the darkest color.

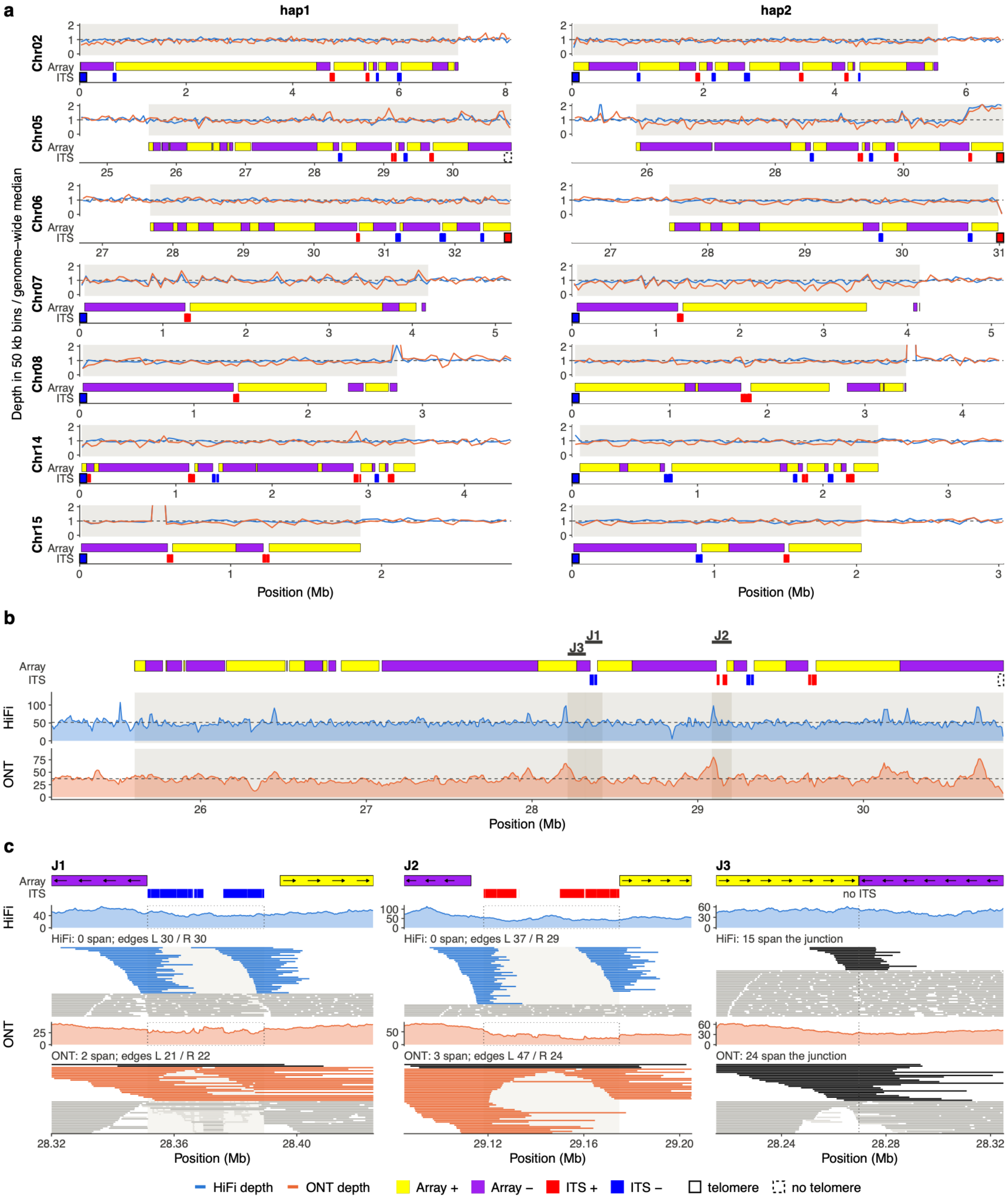


**Extended Data Fig. 5. HiFi and ONT read support across all *P. integerrima* arrays and the orientation junctions of the hap1 Chr05 array**. HiFi (blue) and ONT (orange) reads were mapped to a diploid hap1 + hap2 reference. Array track: satellite monomer runs on the + strand (yellow) and - strand (purple). ITS track: TTTAGGG telomeric-repeat blocks on the + strand (red) and - strand (blue); a black-outlined block marks a canonical telomere and a dashed empty box marks a chromosome end without one. **a,** All 14 arrays (7 chromosomes x 2 haplotypes; grey) with up to 1 Mb of flanking sequence. Depth in 50 kb bins divided by the genome-wide median outside arrays (HiFi 52x, ONT 37x); the dashed line marks 1. No array contains an assembly gap, and 13 of 14 are capped by a canonical telomere. **b,** The 5.24 Mb hap1 Chr05 array (25.60 to 30.84 Mb). Depth in 10 kb bins; dashed lines mark the genome-wide medians. Darker bands mark the windows J1 to J3 enlarged in **c. c,** Junctions where monomer orientation changes, with (J1, J2) or without (J3) an ITS cluster. For each: HiFi and ONT coverage in 250 bp bins and aligned reads, one line per read (up to 45 rows drawn). Black, reads spanning the ITS cluster (dotted box) or junction (dotted line) with at least 5 kb on each side; blue or orange, reads crossing an ITS edge with at least 2 kb on each side; grey, other reads. Counts above each track include all reads.

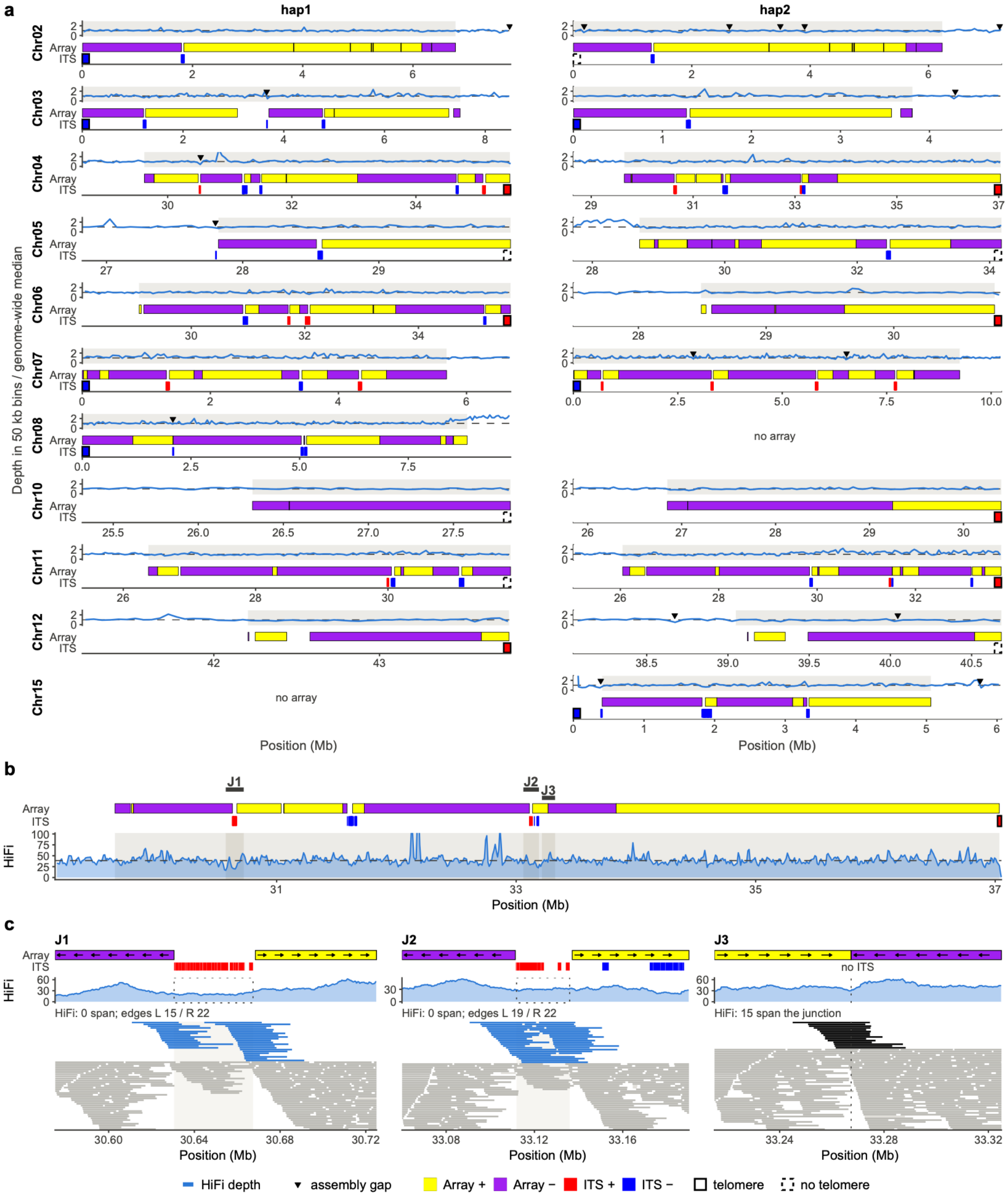


**Extended Data Fig. 6. HiFi and ONT read support across all *P. vera* ‘Gumdrop’ arrays and the orientation junctions of the hap2 Chr04 array**. HiFi (blue) reads were mapped to a diploid hap1 + hap2 reference. Array track: satellite monomer runs on the + strand (yellow) and - strand (purple). ITS track: TTTAGGG telomeric-repeat blocks on the + strand (red) and - strand (blue); a black-outlined block marks a canonical telomere and a dashed empty box marks a chromosome end without one. **a,** All 20 satellite arrays (11 chromosomes x 2 haplotypes; grey) with up to 1 Mb of flanking sequence; "no array" marks a chromosome whose array is present in one haplotype only. Depth in 50 kb bins divided by the genome-wide median outside arrays (39x); the dashed line marks 1. Array and ITS tracks below each panel. Black triangles mark assembly gaps (100 N). Median depth inside every array is 0.88 to 1.17 times the genome-wide level, every internal array boundary is crossed by 12 to 42 HiFi reads, and 13 of the 19 arrays are capped by a canonical telomere (Table S1). **b,** The 7.38 Mb hap2 Chr04 array (29.65 to 37.03 Mb), which runs to the chromosome end. Depth in 10 kb bins; the dashed line marks the genome-wide median. Darker bands mark the windows J1 to J3 enlarged in **c. c,** Junctions where monomer orientation changes, with (J1, J2) or without (J3) an ITS cluster. For each: HiFi coverage in 250 bp bins and aligned reads to hap2, one line per read (up to 60 rows drawn). Black, reads spanning the ITS cluster (dotted box) or junction (dotted line) with at least 5 kb on each side; blue, reads crossing an ITS edge with at least 2 kb on each side; grey, other reads. Counts above each track include all reads.

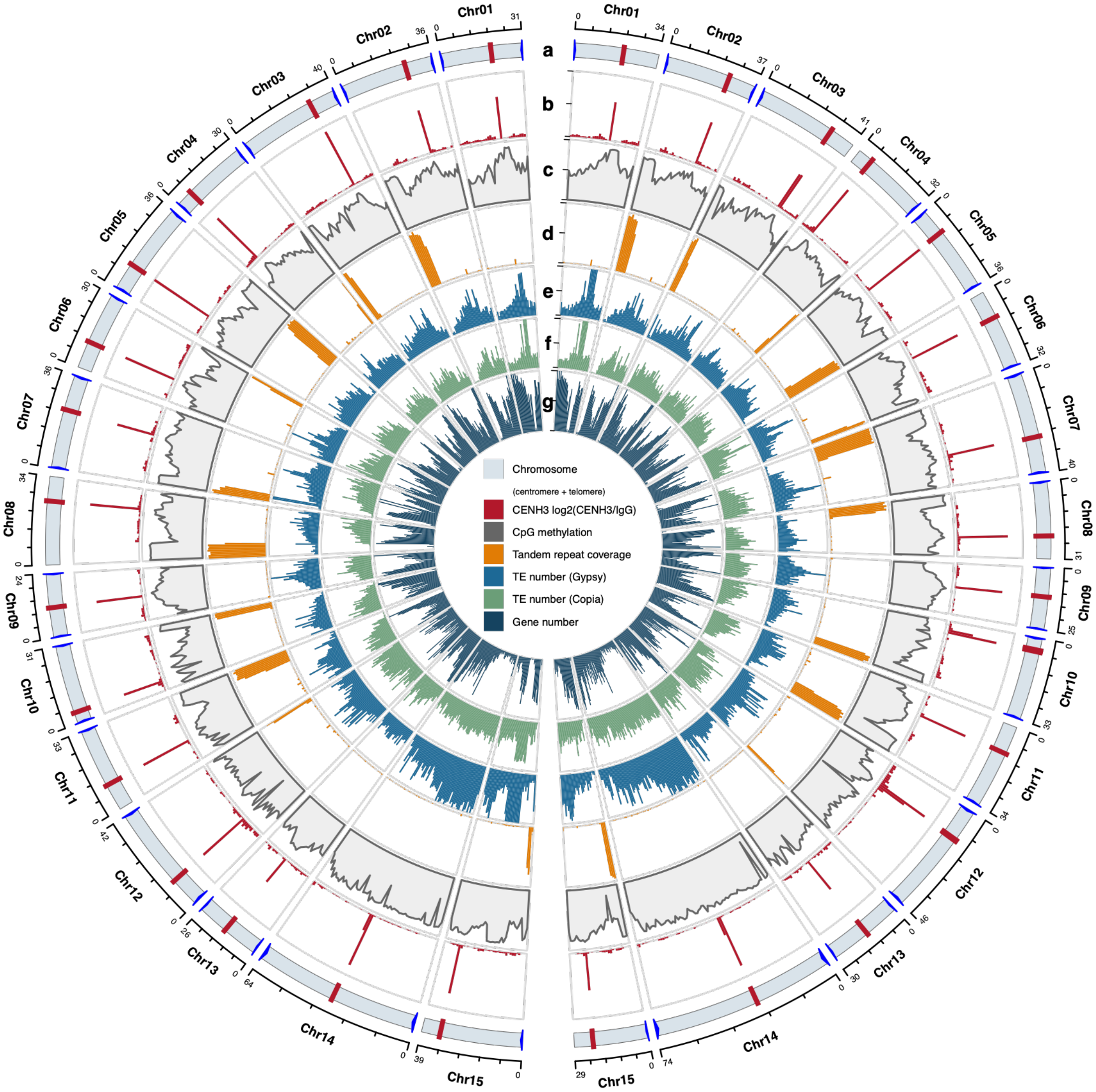


**Extended Data Fig. 7. Genome-wide circos plot of both haplotypes of *P. vera* ‘Golden Hills’.** Chromosome axes show 0 and the true chromosome length in megabases (Mb) at each end, with four evenly spaced, unlabeled minor tick marks between them. Haplotype 1, right; Haplotype 2, left, chromosome order mirrored, binned in 1 Mb windows. **a,** chromosome ideogram, with the centromere position marked by a solid box (colored to match the CENH3 track in **b**; drawn at a minimum visual width where the true centromere is narrower) and canonical telomere presence marked by an inward-pointing blue triangle at the corresponding chromosome end, based on detection of the telomeric repeat motif. **b,** log2(CENH3/IgG) enrichment from CENH3 CUT&RUN, averaged across two replicates; bins with net depletion (negative values) are clipped to zero so the track shows only enrichment. **c,** CpG methylation, plotted as the fraction of analyzed CpG sites per bin that are highly methylated (per-site modification score ≥ 80%) from PacBio HiFi long-read methylation calling, shown as a shaded line. **d,** tandem repeat coverage, the fraction of each bin covered by tandem repeats identified with TRASH. **e,** LTR/Gypsy and **f,** LTR/Copia retrotransposon counts per bin, from EDTA annotations filtered to remove elements overlapping tandem repeats/satellite arrays. **g,** protein-coding gene count per bin. In **e–g,** bin values above the 98th percentile (calculated across both haplotypes combined) are capped at that value so that a small number of outlier bins (e.g., a dense gene cluster) do not compress the dynamic range of the rest of the genome; capped bins are drawn at the ceiling height rather than omitted.

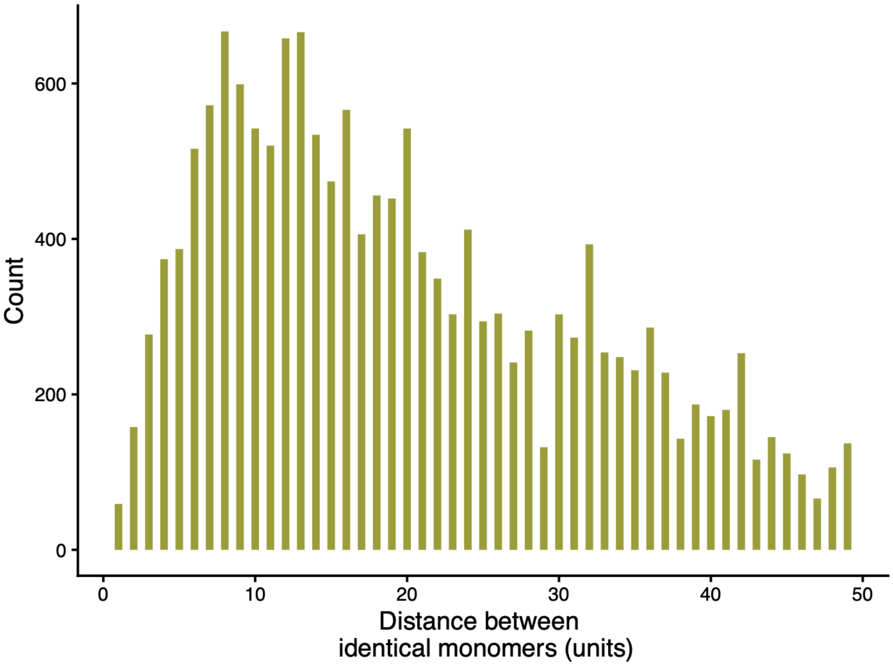


**Extended Data Fig. 8. Short-range distance distribution between identical satellite monomers in *P. vera* 'Kerman' hap2 Chr07.** Zoomed complement to Fig. 2f, showing the count of identical monomer pairs at distances of 1–50 repeat units only. The broad plateau with a mode around 7–15 units and a gradual decline toward 50 units reveals the fine-scale periodicity of local step-chain duplications, in which small monomer blocks are copied to immediately adjacent positions within the array.

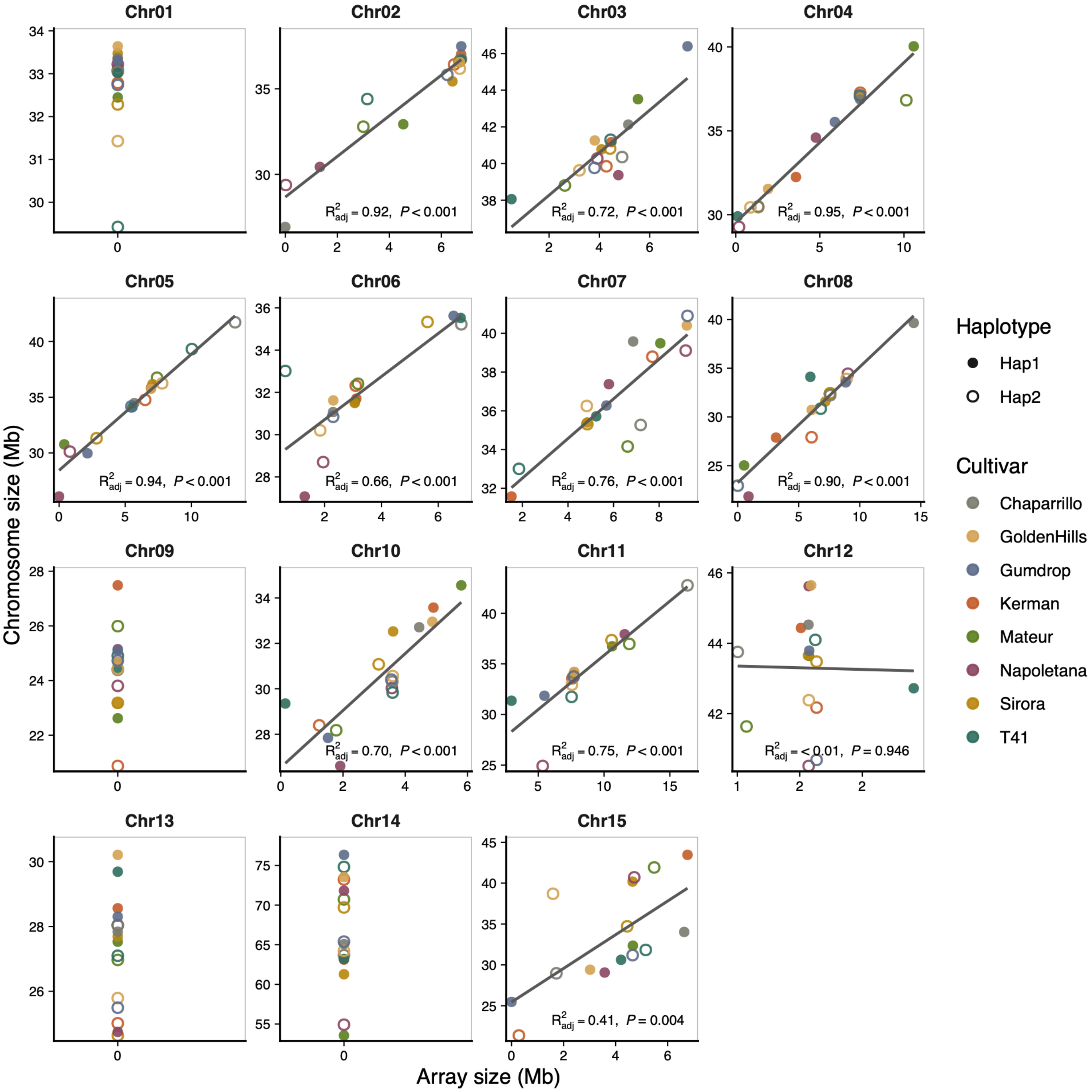


**Extended Data Fig. 9. Satellite array size is a primary driver of chromosome length variation in the *P. vera* pan-genome.** Scatter plots of satellite array size versus total chromosome size across all 16 *P. vera* haplotypes, shown per chromosome. Points are colored by cultivar; filled and open symbols indicate hap1 and hap2, respectively. Strong positive correlations ($R^2$adj = 0.66–0.95, $P < 0.001$) are observed on 9 out of 11 array-bearing chromosomes (Chr02–Chr08, Chr10, and Chr11). Chr15 shows weaker correlation ($R^2$adj = 0.41, $P = 0.004$). No significant correlation exists on Chr12, which carries little array sequence, confirming that variation in array content is the dominant source of chromosome-size polymorphism in *P. vera*. Chr01, Chr09, Chr13, and Chr14 are array-lacking chromosomes in *P*. *vera* pan-genome.

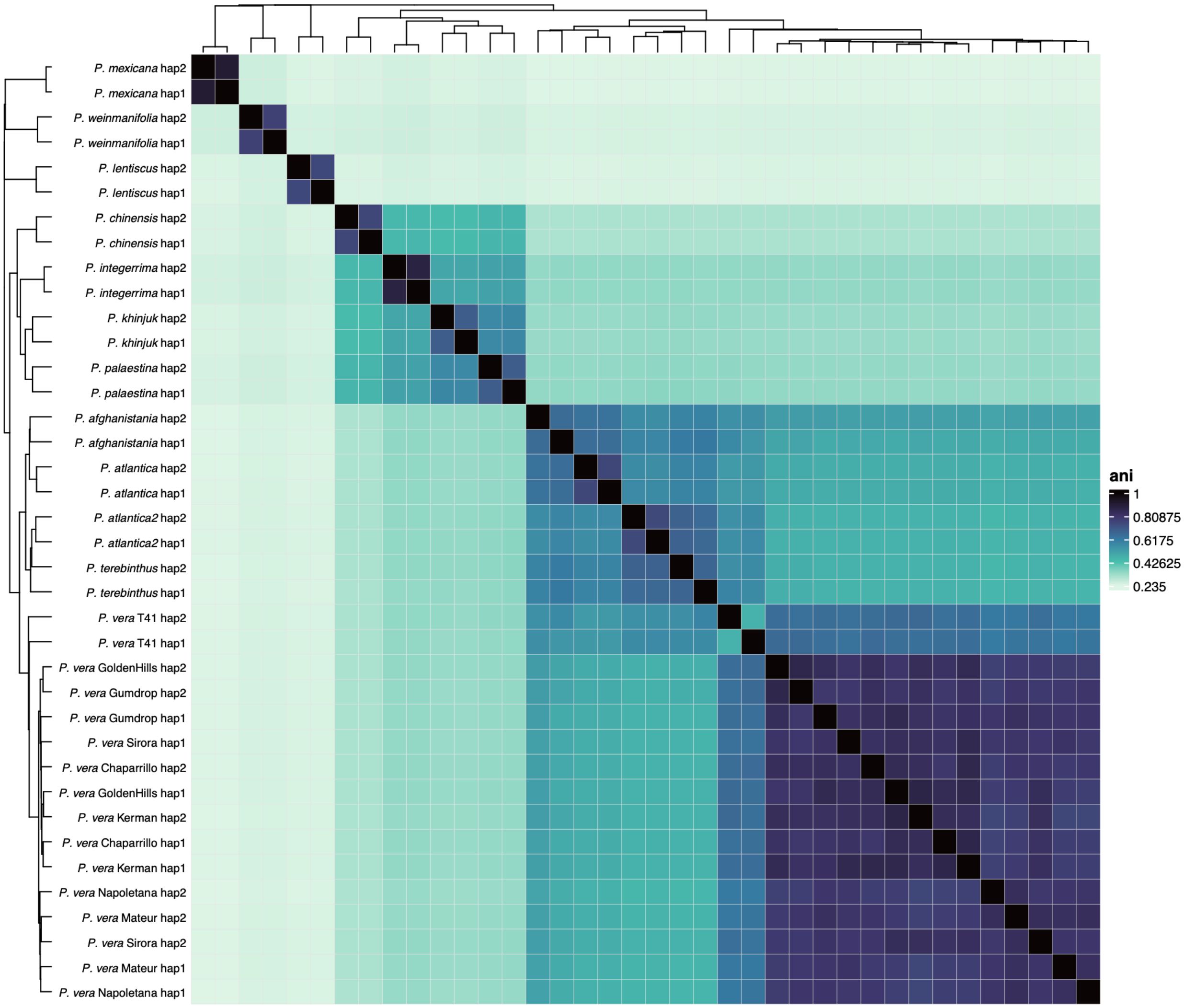


**Extended Data Fig. 10. Whole-genome k-mer analysis among all 38 *Pistacia* haplotype assemblies.** Symmetric pairwise ANI heatmap of all haplotype assemblies, clustered by Unweighted Pair Group Method with Arithmetic mean (UPGMA) dendrogram (color scale: dark navy = ANI 1.0; light teal = low ANI). Strong intra-species similarity blocks are visible along the diagonal. *P. vera* cultivars form the largest high-similarity cluster (bottom-right), consistent with their shared domestication history. *P. mexicana* and *P. weinmannifolia* are the most basal taxa, appearing as distinct early-branching clusters in the dendrogram.

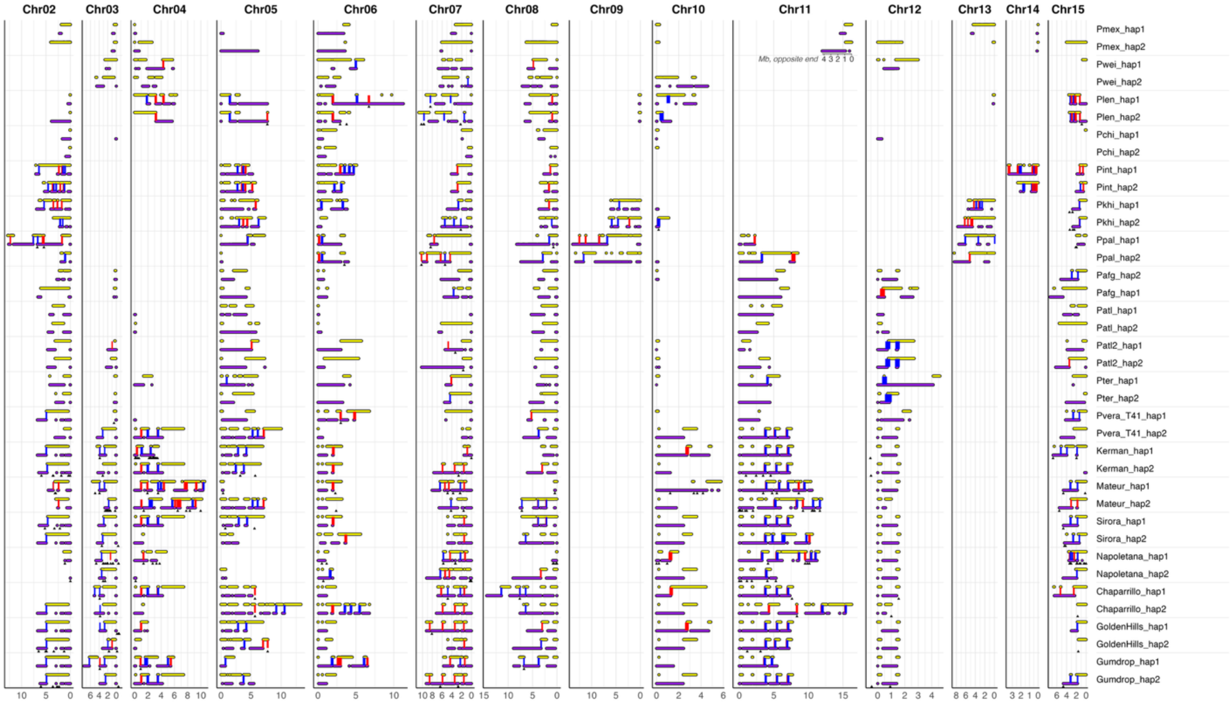


**Extended Data Fig. 11. Super-pangenomic chromosome-scale visualization of structural dynamics within arrays.** It shows pervasive, punctuated orientation-switching events. Interstitial telomeric sequences (ITSs) embedded within arrays are highlighted in red for positive and blue for negative orientations, marking inversion and duplication breakpoints where large-scale structural rearrangements have introduced internal telomeric motifs. Purple and yellow denote the two strands (−/+). Black triangles at the bottom of each array indicate assembly gaps. Chromosome 1, the only array-lacking chromosome across the genus, is excluded.

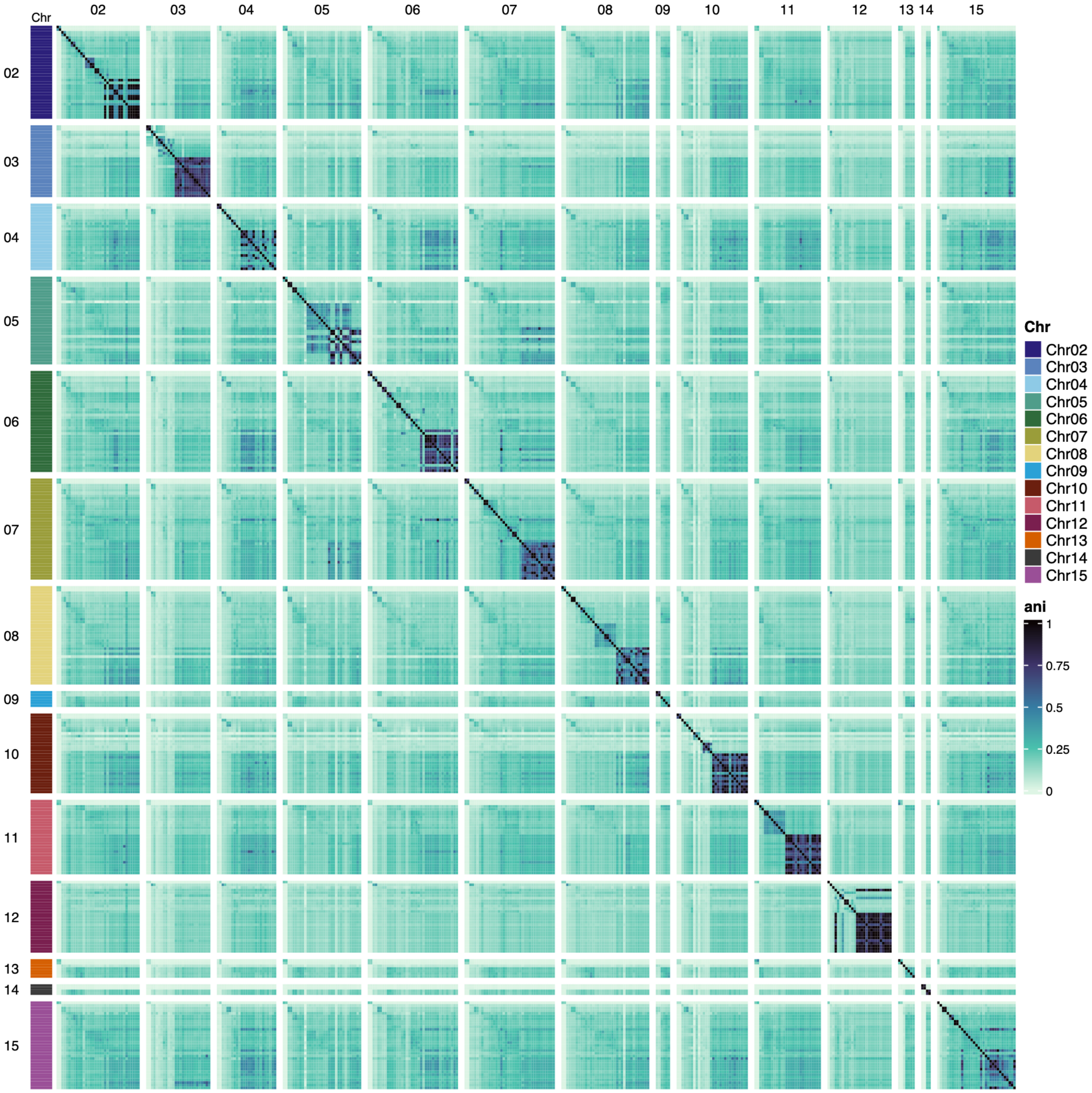



**Extended Data Fig. 12. K-mer-based sequence similarity among 368 satellite arrays across the *Pistacia* super-pangenome.** All-by-all pairwise average nucleotide identity (ANI) matrix derived from k-mer comparisons of 368 satellite-array regions, with rows and columns grouped by each chromosome; arrays are ordered according to the *Pistacia* phylogeny, from *P. mexicana* to *P. vera*. Chromosome membership is indicated by the colored bars on the left and chromosome labels along both axes. Colors represent pairwise ANI, with darker colors indicating higher sequence similarity. High similarity is strongly enriched within diagonal blocks representing arrays from the same chromosome, revealing pronounced chromosome-associated polymorphism of satellite-array sequences. Comparisons between arrays on different chromosomes generally show substantially lower similarity, although discrete off-diagonal regions of elevated similarity indicate several cases of sequence sharing between nonhomologous chromosomes, examined in greater detail in Fig. 4b-d.

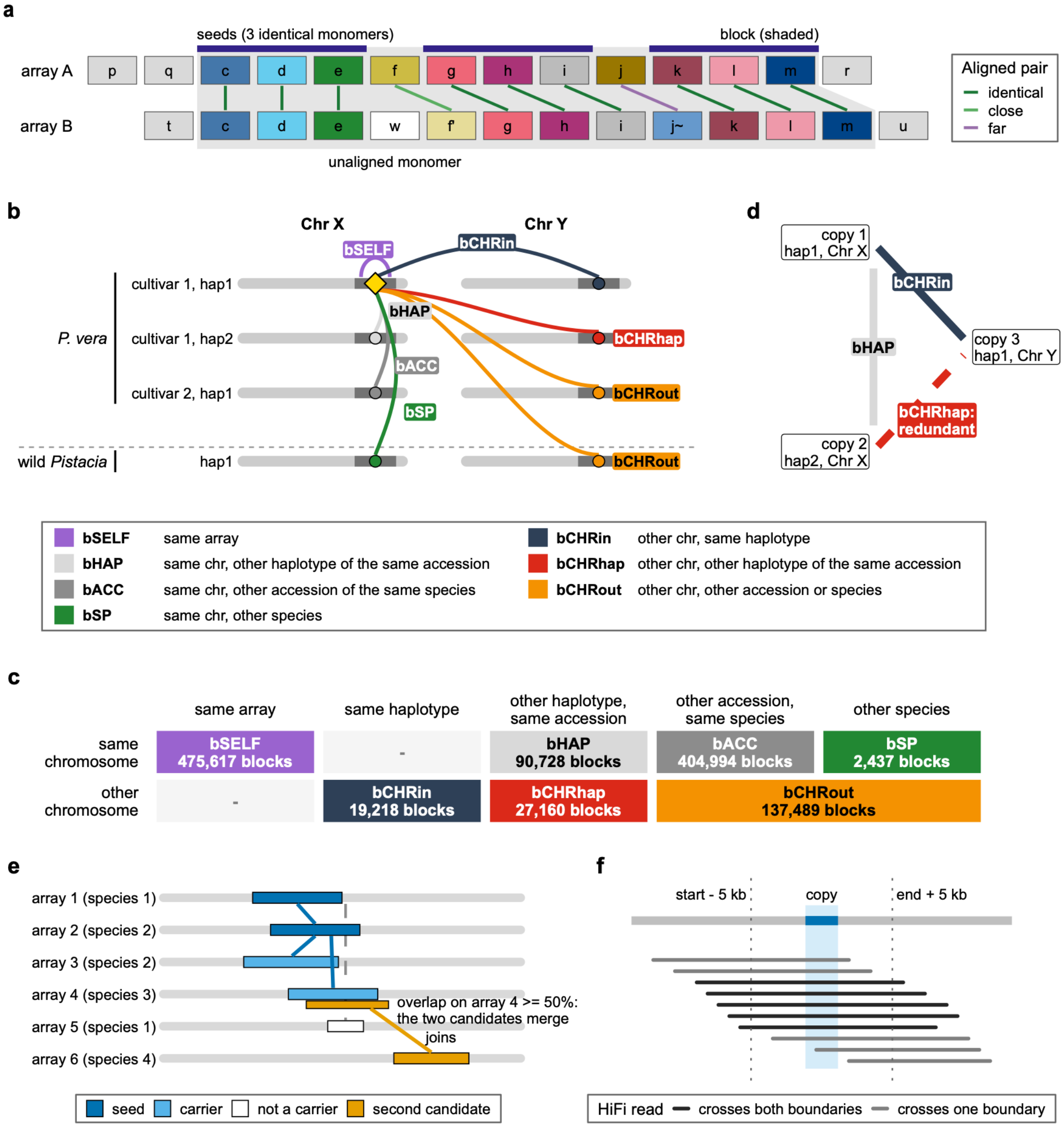



**Extended Data Fig. 13. Detection and classification of copied stretches between satellite arrays.** **a,** Boxes are monomers (about 178 bp) of two arrays; the same letter means an identical sequence. Seeds (dark bars) are runs of three identical consecutive monomers shared by both arrays; seeds on one diagonal are chained and extended into a block (shaded). Lines join aligned pairs: identical, close (≤ 5 bp divergence; f, f') or far (> 5 bp; j, j~); w is unaligned. **b,** The class of a block depends on where its other copy lies relative to, for example, one copy on Chr X of *P. vera* cultivar 1, hap1. Rows are hap1 and hap2 of cultivar 1, hap1 of cultivar 2 and hap1 of a wild *Pistacia* species (below the dashed line); dark segments are satellite arrays. The key below **b** and **d** defines each class (chr, chromosome). **c,** Number of final blocks per class. Dashes mark combinations that cannot occur. **d,** One Chr X to Chr Y transfer seen from both Chr X alleles gives a bHAP, a bCHRin and a bCHRhap block. The bCHRhap block adds no event and was flagged as redundant (6,891 of 24,086). **e,** A seed block (dark blue; between chromosomes or species, >= 20 aligned monomers) and every array whose block covers ≥ 50% of the seed interval (carriers, light blue) form a candidate stretch; array 5 covers less and is not a carrier. Candidates spanning ≥ 2 species were kept, and candidates whose carrier intervals overlap by >= 50% were merged (orange; array 6 joins), giving 235 shared stretches. **f,** A copy is supported by HiFi reads of its accessions when ≥ 3 reads span each boundary with ≥ 5 kb on both sides (black; dotted lines mark 5 kb), depth is 0.5 to 1.8 times the array median, and fewer than 3 reads are clipped at a boundary; grey reads span one boundary. Both copies were supported for 82.5% of blocks between arrays.

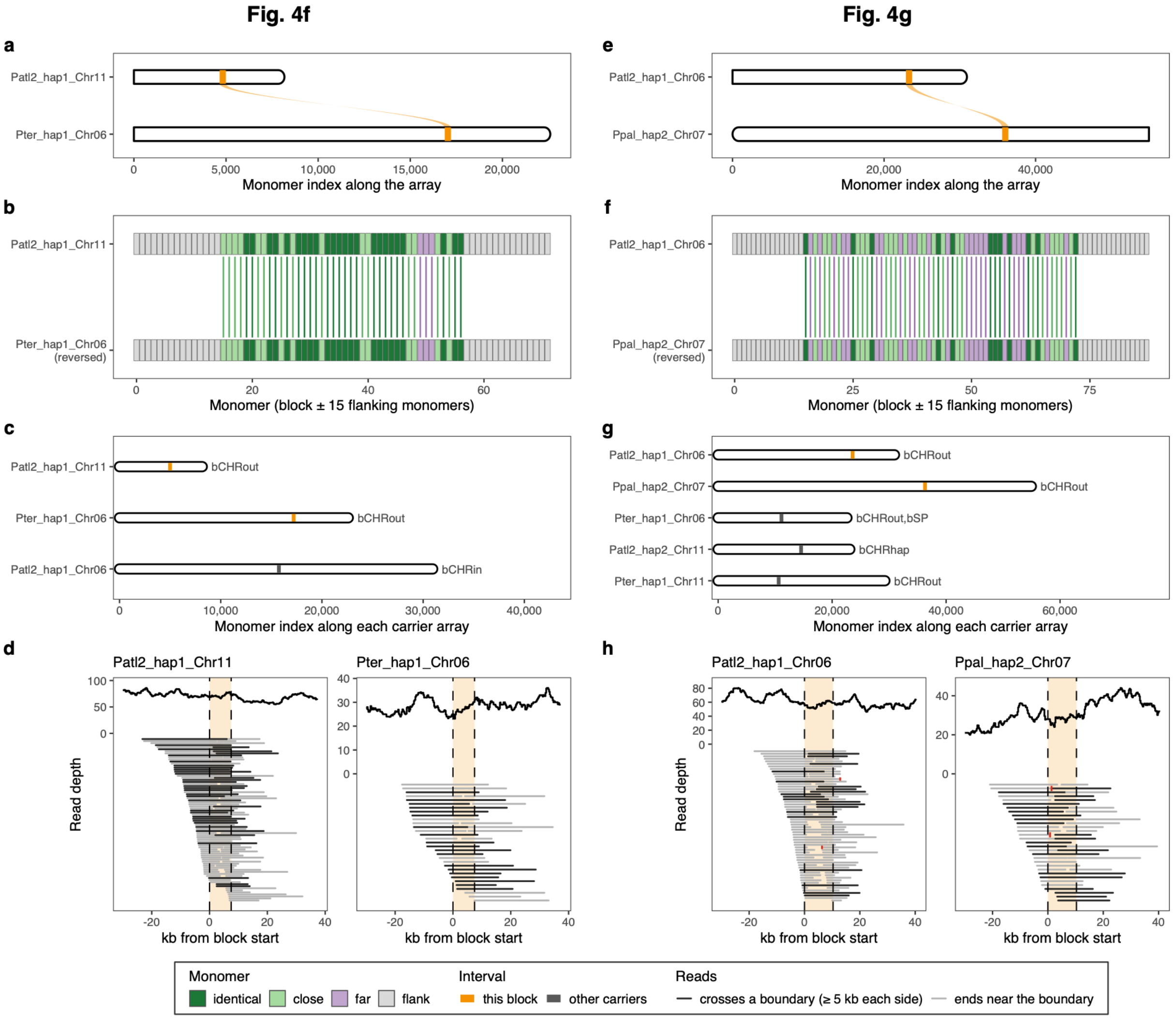


**Extended Data Fig. 14. Two blocks of stretch MS001 shared between chromosomes of different *Pistacia* species.** (**a–d**) Block p18 (Fig. 4f) between *P. atlantica* accession 2 (Patl2) hap1 Chr11 and *P. terebinthus* (Pter) hap1 Chr06. (**e–h**) Block p12 (Fig. 4g) between Patl2 hap1 Chr06 and *P. palaestina* (Ppal) hap2 Chr07. (**a, e),** Position of the block (orange) in each satellite array, drawn to scale by monomer index; the rounded end faces the chromosome end. **(b, f),** Monomer alignment of the block with 15 flanking monomers (grey) on each side; boxes are monomers (~178 bp) colored by sequence divergence to the aligned partner (identical; close, ≤ 5 bp; far, > 5 bp); the lower copy is in reverse order and drawn reversed. **(c, g),** Arrays carrying the same stretch (block covering ≥ 50% of it), with the classes of the supporting blocks. **(d, h),** HiFi read depth (250 bp bins) and reads overlapping each copy boundary (copy shaded, ± 30 kb); black reads cross a boundary with ≥ 5 kb on both sides; red ticks mark read ends with ≥ 1 kb clipped. All four copies are supported by HiFi reads.

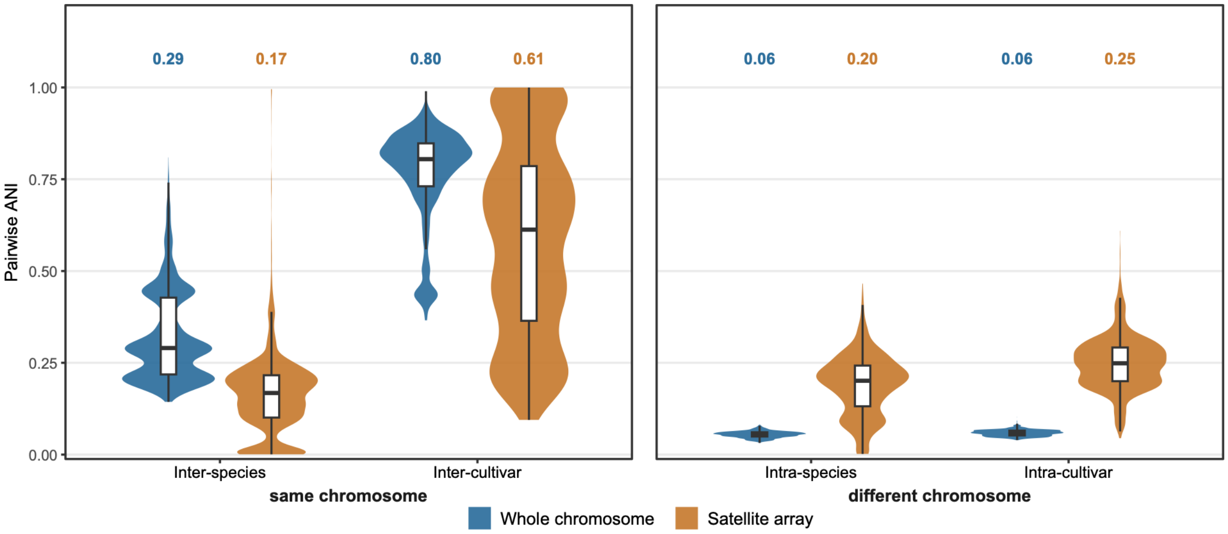



**Extended Data Fig. 15. K-mer similarity of whole chromosomes and satellite arrays across four comparison classes.** Paired violin and box plots show pairwise ANI for whole chromosomes (blue) and satellite arrays (brown) for inter-species, inter-cultivar, intra-species and intra-cultivar comparisons, grouped into comparisons between the same chromosome and between different chromosomes. Numbers above each distribution are the median. Whole chromosomes were moderately similar between corresponding chromosomes of different species (median ANI 0.29) and highly similar between cultivars (0.80), whereas different chromosomes were uniformly dissimilar in both intra-species and intra-cultivar comparisons (median 0.06). Satellite arrays showed a different pattern. Between species, arrays on corresponding chromosomes had low similarity (median 0.17), slightly lower than arrays on different chromosomes within a species (0.20) or within a cultivar (0.25), consistent with lineage-specific homogenization of satellite array sequence across nonhomologous chromosomes. Arrays on corresponding chromosomes were most similar between cultivars (median 0.61) but varied widely, from about 0.1 to 1.0 on every chromosome, indicating heterogeneous array evolution among cultivars.

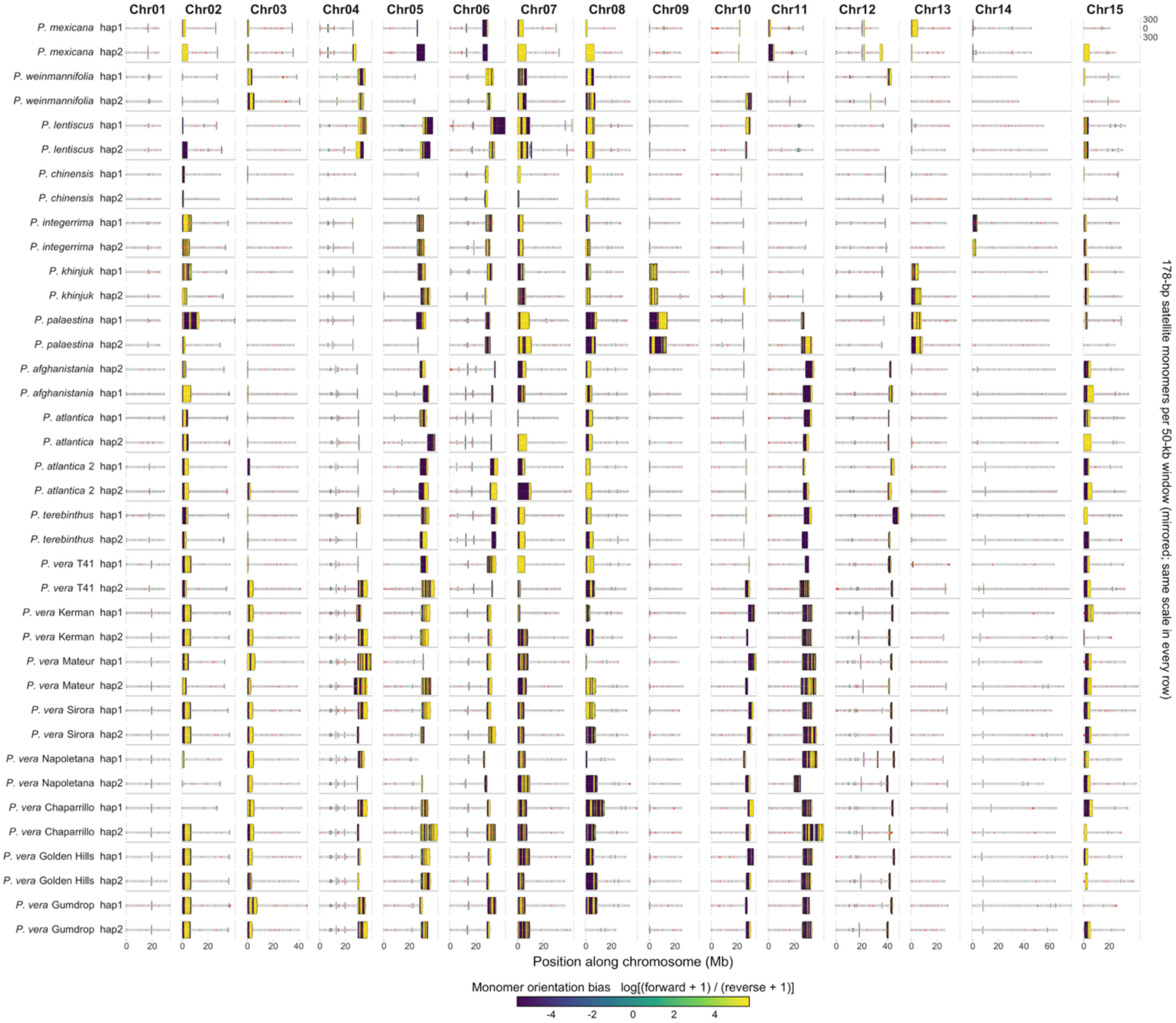


**Extended Data Fig. 16. Genome-wide distribution of the ~178-bp satellite monomers across 38 *Pistacia* haplotypes.** Number of ~178-bp monomers (170–190 bp tandem repeat units) per 50 kb window, in 25 kb steps, along Chr01–Chr15 (columns) for each of the 38 haplotypes (rows). Counts are mirrored above and below each chromosome axis on a scale shared by all rows (0–300 monomers per window, labelled in the top row; windows above 300 are drawn at the limit). Bars are colored by monomer strand composition, log[(forward + 1) / (reverse + 1)], from dark purple (reverse-strand dominant) to yellow (forward-strand dominant), and red ticks mark windows containing telomeric repeats. Rows are ordered by *Pistacia* phylogeny with hap1 above hap2, and light grey rules separate species and cultivars.

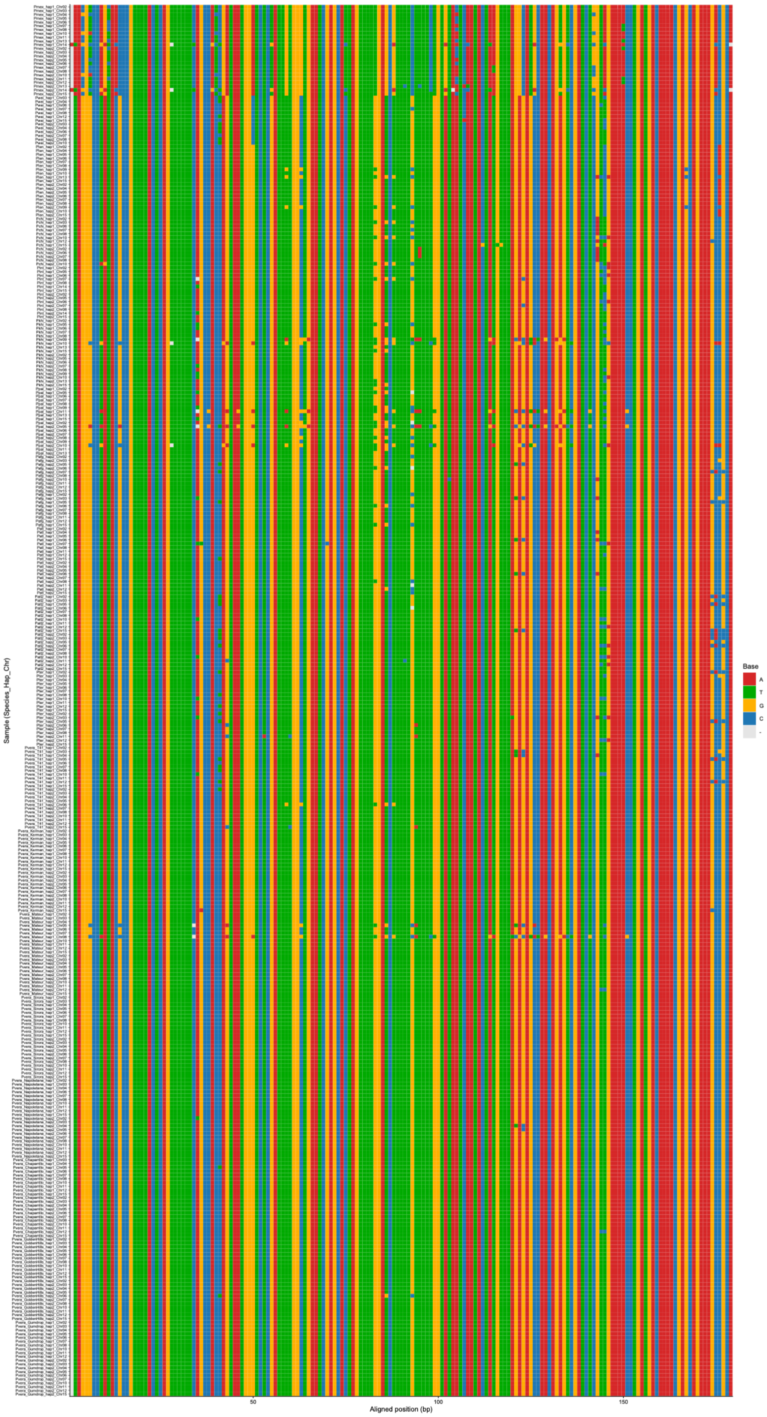


**Extended Data Fig. 17. Consensus satellite monomer for each of 368 arrays across 38 *Pistacia* haplotypes.** Each row is one satellite array, that is one accession x haplotype x chromosome combination from 11 wild species Pmex (*P. mexicana*), Pwei (*P. weinmannifolia*), Plen (*P. lentiscus*), Pint (*P. integerrima*), Pchi (*P. chinensis*), Pkhi (*P. khinjuk*), Ppal (*P. palaestina*), Patl and Patl2 (two *P. atlantica* accessions), Pafg (*P. afghanistania*) and Pter (*P. terebinthus*) and 8 *P. vera* cultivars (T41, Sirora, Napoletana, Mateur, Kerman, Gumdrop, GoldenHills and Chaparrillo), two haplotypes each, on Chr02 to Chr15. The consensus is the most abundant base at each column of that array’s aligned 178 bp monomers, after removing gap-dominant columns. The 368 consensus sequences were aligned to one another with MAFFT and are shown as a 179-column alignment; 102 columns are invariant and 77 variable, so the monomer is effectively 178 bp in every array. The 368 arrays resolve into 87 distinct consensus monomers, one of which is shared by 200 arrays; the 172 *P. vera* arrays carry only 16. Tiles are colored by base (A red, T green, G orange, C blue, gap grey). Rows are ordered by accession, hap1 above hap2, then Chr02 to Chr15.

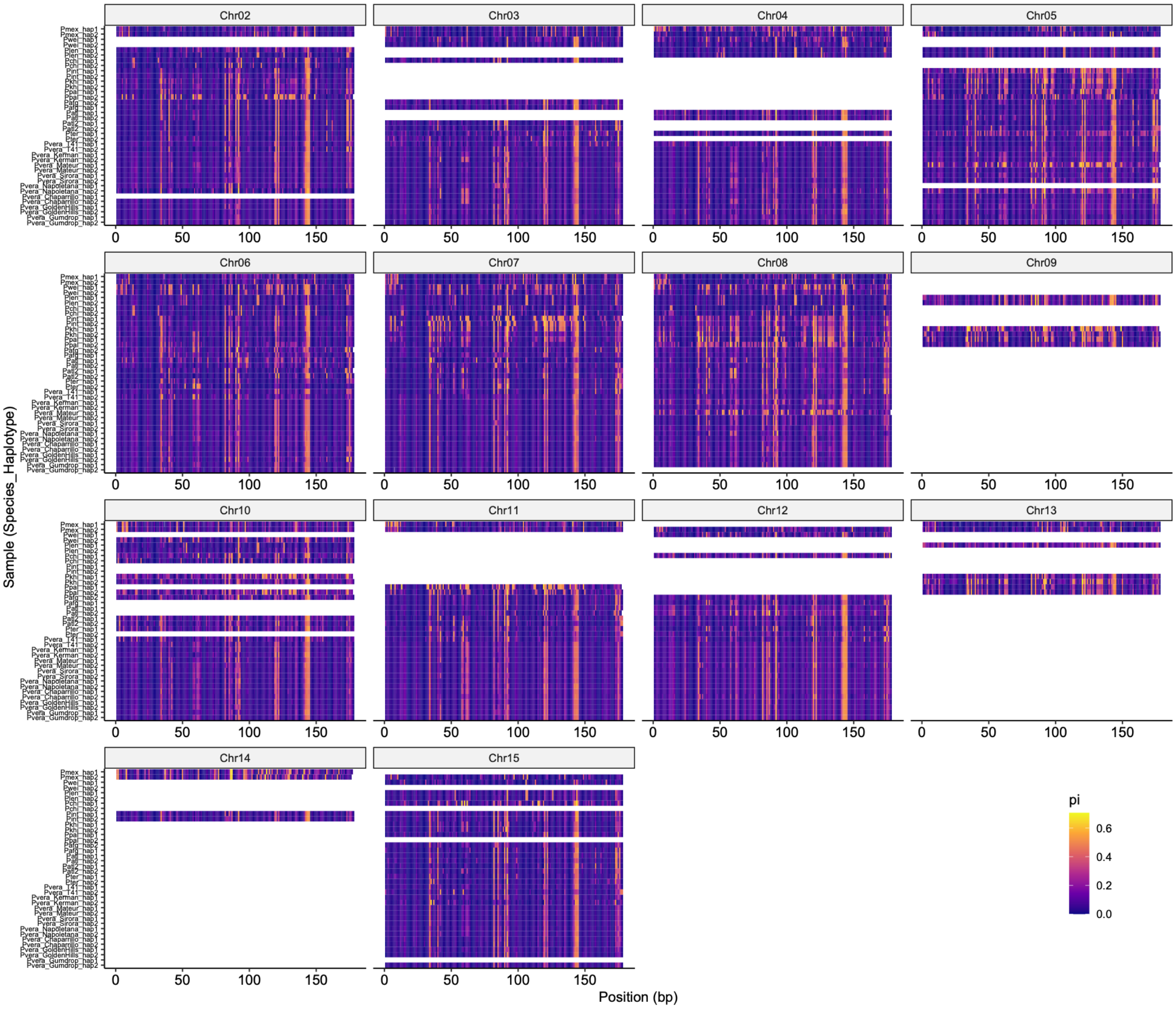


**Extended Data Fig. 18. Per-position nucleotide diversity of the satellite monomer for every array-bearing haplotype and chromosome across 38 *Pistacia* haplotypes.** At each position, $\pi = 1 - \Sigma p^2$ over the frequencies of A, C, G and T among all monomers of that array, gaps excluded, so 0 marks an invariant position and 0.75 is the four-base maximum. Panels are chromosomes Chr02 to Chr15; rows within a panel are the 38 haplotypes, hap1 above hap2, and a blank row indicates no satellite array. Fill, $\pi$ on the plasma scale; x axis, position along the 178 bp monomer, scaled freely per panel.
